# Development of a stable five-species activated sludge model consortium as a tool for bottom-up aggregation and interaction studies

**DOI:** 10.64898/2026.12.18.774877

**Authors:** L. Parret, M. De Pauw, K. Simoens, B. Horemans, J. De Vrieze, I. Smets

**Author notes:** Shared first author (L. Parret, M. De Pauw). Corresponding author’s.

## Abstract

Current top-down studies of activated sludge often fail to fully explain the complex interactions observed within these communities. Bottom-up pure-culture studies offer a complementary approach to open the black box and obtain fundamental insights into the roles and interactions of individual microbial species. This research contributes by establishing a five-species model consortium representing the functional (C-, N-, and P-removal) and structural characteristics (filamentous backbone and production of extracellular polymeric substances (EPS)) of an activated sludge floc, enabling investigation of the impact of different operational conditions without community shifts. A stable consortium exhibiting floc-like aggregation was established in a sequencing batch reactor, without wash-out of any constituent species. Consistent carbon removal was observed while nitrification, and, therefore, nitrogen removal deteriorated over time, likely due to oxygen limitations. No phosphate removal through cycling was observed, supporting the hypothesis that *Tetrasphaera japonica* does not possess true phosphate accumulation capacities. The hydrogel-like EPS of the denitrifier enabled entrapment of nitrifier microcolonies and of granule-like clusters of the (alleged) phosphate accumulating organism. Future research with this consortium can further elucidate the functional and structural interactions of each player (including in-depth EPS analysis) and verify transferable structural traits to other members of the same functional guild.

## Introduction

Biological wastewater treatment may not be the only type of wastewater treatment but as of today, it is still the most common one due to its low cost [1]. The microbial community involved in this process is referred to as activated sludge. This community must exhibit key functional capabilities, including carbon, nitrogen, and phosphorus removal. Structural stability is also essential, in the form of flocs or granules. This aggregation is crucial for several reasons: (1) it enables efficient solid–liquid separation; (2) it ensures the retention of slow-growing yet essential microorganisms (e.g., nitrifiers); (3) it creates spatial microenvironments that support metabolic interactions; and (4) it protects microbial populations from unfavorable environmental conditions [2][3][4]. Structural stability is enabled by a filamentous backbone and structural extracellular polymeric substances (stEPS). These stEPS consist of the polymers responsible for hydrogel formation and the development of a tertiary network structure and represent a specific subset of the overall EPS [5][6].

Historically, activated sludge was studied from a black-box perspective, reflecting the chemical engineering origins of wastewater treatment. In combination with the lack of in-depth microbiological monitoring tools, the microbial complexity went largely unseen [7][8]. The development of molecular techniques, such as Fluorescent In-Situ Hybridization (FISH) and metagenomics, allowed for a more precise study of the microbial diversity in the activated sludge and is classified as top-down research because one starts from the actual, full complexity community [9][10]. Due to this full complexity, top-down studies often yield inconclusive results because, e.g., a change in operational conditions has an impact on (the dynamics of) several species of which the separate contributions cannot be disentangled. Through bioaugmentation studies, the roles of specific microbial players can be studied but the bioaugmentation success is often limited and the complexity remains high [11][12]. Therefore, bottom-up approaches, in which specific isolates are investigated and cocultured, offer a complementary strategy and can further unravel the complexity of activated sludge community dynamics. Indeed, working with a coculture of a limited number of defined species, allows for the decoupling of changing operational conditions and microbial community shifts, as demonstrated in areas other than biological wastewater treatment [13][14][15][16].

Evidently, when working with single species, their relevance for the real activated sludge community needs to be ensured. A model activated sludge consortium should, therefore, incorporate relevant wastewater species and reflect the functional guilds (N-cycle bacteria, P-accumulators, heterotrophs) and structural guilds (microcolony-formers, EPS-producers and filament-formers) present in a real activated sludge community [17][18]. The MiDAS project has generated an elaborate database that lists all microbes detected in wastewater treatment plants (WWTP) or anaerobic digesters, through 16 S rRNA gene sequencing efforts [19][20]. Through the investigation and monitoring of many different WWTPs, it has become clear that there is a main ‘core’ of microbes that is present in most activated sludge communities [21][22]. This knowledge is exploited to choose relevant species for an activated sludge model.

To develop a stable activated sludge model consortium, the Design-Build-Test-Learn (DBTL) framework was applied. In this research, the selection of microbial species was guided by the following design principles: (1) the organism needs to be available in pure culture, preferably as a type strain from a culture collection (e.g., DSMZ, ATCC, etc.); (2) the genus should be commonly found in activated sludge (based on the MiDAS database [19][20]); (3) the organism should be well characterized, with a draft genome available; (4) the key players need to possess functional or structural capabilities for biological wastewater treatment.

*Nitrosomonas europaea* was selected as ammonia oxidizing bacterium (AOB). *Nitrosomonas* is a genus of chemolithoautotrophic bacteria that is commonly found in activated sludge [19]. It oxidizes ammonia to nitrite and has been extensively studied in pure culture [23]. Although ammonia oxidizing archaea (AOA) would provide an alternative [24], they are less abundant than AOB. Given the vast literature on the AOB isolate *Nitrosomonas europaea*, this species already checks all the selection criteria.

*Nitrobacter winogradskyi* was chosen as nitrite oxidizing bacterium (NOB) and oxidizes nitrite to nitrate chemolithoautotrophically. Even though it is not as commonly found in activated sludge as *Nitrospira*, it is still a relevant organism for nitrogen removal processes in for example aerobic granular sludge [25]. In fact, it was long believed to be the most abundant NOB in conventional activated sludge, until *Nitrospira* was discovered. As summarized by [26], their competition lies within their survival strategies: *Nitrospira* is a κ-strategist (higher affinity to low NO_2_^-^ and O_2_ concentrations), while *Nitrobacter* is an r-strategist (higher maximum specific growth rate at high nutrient concentrations). Hence, in low NO_2_^-^ environments such as conventional activated sludge systems, *Nitrobacter* is often outcompeted by *Nitrospira*. Nevertheless, *Nitrobacter* has the added evolutionary advantage that it can also grow mixotrophically on acetate and pyruvate (which explains their presence in granules as investigated by Winkler et al. [25]). Both its r-strategist behavior and its ability to grow mixotrophically make *Nitrobacter* a more robust and faster-growing organism, without the complexity of possibly including complete ammonia oxidation to nitrate (denoted as commamox bacteria), which has been identified for some *Nitrospira* species, such as *Candidatus* Nitrospira inopinata [27].

*Azoarcus communis* was selected as denitrifier (DEN). In general, denitrifying bacteria are highly common but poorly described in engineered systems [19]. *Zooglea* and *Thauera* are often found in activated sludge, and isolates of these genera were also the first starting point of the previous work by An-Sofie Christiaens et al. [11]. In the end, the less-common (though still relevant based on the MiDAS database [19][20]) genus *Azoarcus* was selected for its easier cultivation, which also exhibited floc (and slime) forming properties as associated with *Thauera* and *Zooglea* [19]. The strain *Azoarcus communis* Swub 3 DSM 12120 Rifr -mSc10 was readily available as a mutant strain expressing the fluorescent protein mScarlet-I [11], allowing for straightforward monitoring of *A. communis* in a coculture. Conveniently, *A. communis* cannot use sugars as a carbon source, which can provide a competitive advantage for other species in the consortium. More specifically in our culture media, *A. communis* will use amino acids and peptides from the added yeast extract, and acetate, once it has been formed as a fermentation product.

*Tetrasphaera japonica* was selected as phosphate accumulating organism (PAO). Research on the phylogeny and metabolism of important PAO species in full-scale wastewater treatment plants (WWTP) is still ongoing and has been revisited several times in the past decade [28][29][30][31][32][33][34][35][36][37]. Overall, there are three commonly found genera that are relevant for enhanced biological phosphorus removal (EBPR): *Tetrasphaera* (now identified as *Candidatus* Phosphoribacter [37]), *Candidatus* Accumulibacter, and *Dechloromonas* (now identified as *Candidatus* Azonexus [29]) [29][19]. The main debate about relevance and abundance lies in the distinction between PAOs belonging to the conventional metabolic framework (cPAO) and fermentative PAOs (fPAO) [28]. In the recent work of Kondrotaite et al. [29], a more detailed three-genera model of PAOs is proposed to coexist. An fPAO can ferment complex carbon sources into fermentation products, such as volatile fatty acids (VFAs) and ethanol, while a cPAO is deemed to take up those VFAs, such as acetate, and store them as polyhydroxyalkanoates (PHA) in anaerobic conditions [28]. *Tetrasphaera* and *Ca.* Accumulibacter are the most studied representatives of these two respective subgroups. Note that the relative abundance of *Ca.* Accumulibacter may be underestimated by amplicon-based quantification methods compared to quantitative FISH analyses, which report higher abundances due to the high biovolume of their cells [34][36]. In any case, both occupy their own ecological niche [28][38], and synthesize polyphosphate (polyP) reserves in aerobic conditions. In anaerobic conditions, the stored polyP is broken down and phosphate is released, but since these organisms take up more phosphate than they release again, the anaerobic/aerobic cycling of the EBPR processes allows for a net phosphate removal. Because *Ca.* Accumulibacter is not available in pure culture, *Tetrasphaera japonica* DSM 13192 was selected as a representative of the fermentative PAOs. Note that recently, Singleton et al. [37] reclassified specific *Tetrasphaera* strains as *Ca.* Phosphoribacter and found that they are the most dominant lineage in EBPR. *Tetrasphaera japonica* was not reclassified and still belongs to the *Tetrasphaera* genus. In our culture medium, *Tetrasphaera japonica* can ferment the glucose to acetate in anaerobic conditions and can consume the glucose and acetate in aerobic and anoxic conditions.

*Sphaerotilus montanus* was selected as filamentous organism (FIL). Even though *Microthrix parvicella* is a well-known filament forming bacterium [19] causing bulking and foaming in activated sludge, it was not selected for this study due to the difficulty of growing it in pure culture [39]. As such, organisms belonging to the genus *Sphaerotilus* were investigated. While *S. natans* is a more commonly described filamentous organism within this genus, *S. montanus* was ultimately applied for the coculture, since working with *S. natans* could have several limitations. Preliminary experiments showed generation times of around 3 h in nutrient broth No. 4 (no NaCl) for *S. natans*, which would make it a relatively fast-growing heterotroph in the proposed community. Hence, it could outcompete *A. communis* and *T. japonica* without a way to suppress it. Furthermore, *S. natans* was found to be a facultative filament: it can both grow in a filamentous network and as rod-shaped single cells [40]. According to Pellegrin et al. [40], some *S. natans* strains (e.g., DSM 565 and DSM 566) do exhibit a lower abundance of these single cells, but the risk of *S. natans* overgrowth still led to the selection of *S. montanus* DSM 21226 as the representative filamentous organism. Furthermore, Gridneva et al. [41] reported that the type strains DSM 565 and DSM 21226 have similar characteristic properties and are phylogenetically highly similar, thus proposing to both designate them as *S. montanus*. Under aerobic conditions, *S. montanus* uses the glucose in our medium as C-source.

A model N-cycle aggregate has already been successfully achieved, incorporating the above-introduced AOB, NOB and DEN [42]. By exploiting reversible encapsulation in alginate beads, stable AOB/NOB microcolonies were formed. Together with the EPS-rich matrix produced by the DEN, these bacteria self-arranged themselves into an N-cycling floc. Several fundamental insights were obtained from this N-cycle model. The bottom-up approach revealed for example that nitrifiers experienced reduced physiological stress when organized in co-aggregated microcolonies compared to a planktonic coculture [43]. However, the formation (but not the maintenance) of this aggregation state required the confinement within the beads, suggesting that a structured sludge matrix may be necessary to facilitate the development of similar microcolonies *in situ*. However, further expansion of this N-cycle consortium is required to obtain a representative activated sludge floc model. This research therefore aims to establish a stable five-species floc model consortium, that can represent the functional and structural characteristics of an activated sludge floc. Such a model system can serve as a platform for both fundamental and applied research in the field of wastewater treatment, providing deeper insights into the impact of operational conditions and microbial interspecies interaction.

## Materials and methods

### Bacterial strains and media

*N. europaea* DSM 28437 (AOB) was obtained from DSMZ (Leibniz Institute DSMZ -German Collection of Microorganisms and Cell Cultures GmbH). *N. winogradskyi* DSM 10237 (NOB) was obtained from DSMZ. A mutant of *A. communis* Swub 3 DSM 12120, expressing the fluorescent protein mScarlet-I (*A. communis* Rif*^r^*-mSc) (DEN) was already available in the lab, as described by Christiaens et al. [11]. *T. japonica* DSM 13192 (PAO) was obtained from DSMZ. *S. montanus* DSM 21226 (FIL) was obtained from DSMZ.

Precultures of *N. europaea* were shaken at 150 rpm at 28°C in the dark, in a specific AOB-medium (200 mg-N/L NH_4_Cl, 70 mg/L CaCO_3_, 1420 mg/L Na_2_HPO4, 240 mg/L KH_2_PO_4_, 584 mg/L NaCl, 74 mg/L KCl, 49 mg/L MgSO_4_ • 7 H_2_O, 1 mL/L Trace element solution and 2 mL/L Cresol red solution, in double distilled water and with a pH corrected to 7.8 with 4M NaOH). To ensure the pH stayed in the correct range, 5 wt% NaHCO_3_ was added to the AOB-medium during growth when the medium turned yellow (cf. DSM medium 1583). Trace elements solution contains 25 mL/L 1 M HCl, 45 mg/L MnSO_4_ • 4 H_2_O, 49 mg/L H_3_BO_3_, 43 mg/L ZnSO_4_ • 7 H_2_O, 37 mg/L (NH_4_)_6_Mo_7_O_24_ • 4 H_2_O, 973 mg/L FeSO_4_ • 7 H_2_O and 25 mg/L CuSO_4_ • 5 H_2_O, in double distilled water. Cresol red solution contains 500 mg/L cresol red in double distilled water.

Precultures of *N. winogradskyi* were shaken at 150 rpm at 28°C in the dark, in a specific NOB-medium (200 mg-N/L NaNO_2_, 70 mg/L CaCO_3_, 1420 mg/L Na_2_HPO_4_, 240 mg/L KH_2_PO_4_, 584 mg/L NaCl, 74 mg/L KCl, 49 mg/L MgSO_4_ • 7 H_2_O, 1 mL/L Trace element solution and 2 mL/L Cresol red solution, in double distilled water and with a pH corrected to 7.8 with 4M NaOH). Combined precultures of *Nitrosomonas europaea* and *Nitrobacter winogradskyi* were grown in AOB-medium and shaken at 150 rpm at 28°C in the dark.

*A. communis* Rif*^r^* -mSc was plated first on solid Tryptic Soy Agar (TSA) with an addition of 20 mg/L gentamicin and 20 mg/L rifampicin. Pure colonies were picked and precultured in liquid Tryptic Soy Broth (TSB) by shaking at 150 rpm and at 28°C in the dark.

Precultures of *T. japonica* were stirred at 150 rpm at 30°C, in TSB.

Precultures of *S. montanus* were statically incubated at 30°C, in Modified Synthetic Tap Water (MSTW) medium (4000 mg/L HEPES, 500 mg/L yeast extract, 500 mg/L glucose, 191 mg/L NH_4_Cl, 136 mg/L KH_2_PO_4_, 120 mg/L NaOH, 303 mg/L KOH, 246 mg/L MgSO_4_ • 7 H_2_O, 441 mg/L CaCl_2_ • 2 H_2_O, 1 mL/L trace element solution and 2 mL/L cresol red solution, in double distilled water and corrected to pH 7.2 with 4M NaOH).

The initial five-species consortium was cultured in CC5 medium (6000 mg/L HEPES, 500 mg/L yeast extract, 500 mg/L glucose, 191 mg/L NH_4_Cl, 136 mg/L KH_2_PO_4_, 0.5 mg/L NaCl, 75 mg/L KCl, 50 mg/L MgSO_4_ • 7 H_2_O, 147 mg/L CaCl_2_ • 2 H_2_O, 1 ml/L trace element solution and 2 mL/L cresol red solution, in double distilled water and pH corrected to 7.2 with 4M NaOH). For the second run, the five-species consortium was cultured in MSTW medium (as introduced in the previous paragraph).

### Reactor operation

The BIO-SPEC reactor set-up, as described in [44], was first operated in batch mode and then operated in sequencing batch reactor (SBR) mode with a nominal working volume of 400 mL at 25°C. The exact SBR cycle is explained in the Results section. By introducing automated feeding and withdrawal, a selection pressure for settling biomass was applied. The withdrawal tube is located at the top of the vessel and takes out approximately 50 mL of liquid by height after a settling phase of 30 min. In this way, non-settling planktonic biomass with a maximum specific growth rate smaller than the dilution rate should be washed out [45]. The dilution rate is the inverse of the hydraulic retention time (HRT), which was set to 2 days, with a complete SBR cycle every 6 h. Regardless of the specified conditions, 50 mL of fresh medium was added to the reactor at the start of each cycle. Anaerobic/anoxic or aerobic conditions are obtained by sparging N_2_ or air, respectively. The flow rate was set to 1 vvm (volume air per volume liquid per minute) at the start of the experiment, based on air. During anoxic conditions, denitrification can be favored by spiking extra carbon (5 mL) at the end of the preceding aerobic phase. This spiking solution contained 11 mM (2000 mg L^-1^) glucose or 33 mM (2000 mg L^-1^) acetate (COD:N of 3:1), or both combined with nitrate (5.6 mM (1000 mg L^-1^) glucose, 17 mM (1000 mg L^-1^) acetate, 36 mM (500 mg-N L^-1^) KNO_3_, (COD:N of 4:1)). By spiking acetate as well as glucose, both the (partial) denitrification capacity of *A. communis* and *T. japonica* is triggered. Feeding at the start of the cycle was done using a Watson-Marlow^TM^ 205U/CA multi-channel cartridge pump and “978.0142.00+ Marprene 1.42 mm bore yellow/yellow” tubing. For the wasting and addition of C-source spiking solutions “Cole-Parmer^TM^ Masterflex Easy-Load” pumps fitted with Pharmed^TM^ 3.2 mm ID ×6.3 mm OD tubing were applied.

### Microscopy

Brightfield, phase-contrast and fluorescence images were captured using an Evident IX83 inverted microscope. SYTO9 fluorescence was detected using the U-FBWA filter set (excitation: 460-495 nm and emission: 510-550 nm). mScarlet-I fluorescence was imaged using the U-FGWA filter set (excitation: 530-550 nm and emission: 575-625 nm). Confocal laser scanning microscopy (CLSM) images were obtained using an Evident Fluoview FV1000 microscope. The presence of mScarlet-I fluorescence was used to identify DEN within aggregates, whereas mScarlet-I-negative, SYTO9-positive biomass was classified as AOB/NOB, PAO or FIL based on aggregate or cell size and morphological characteristics.

### DNA extraction and qPCR

The DNA extraction was performed using the QIAamp DNA Mini Kit (Qiagen) following the instructions of the manufacturer. To obtain a quantitative measure of the biomass in the reactor, qPCR primers and (TaqMan) probes were developed for all five species (see Table S1). By targeting relevant (and within this community unique) genes, the growth of every individual member can be monitored. The sequences of *amoA* of *N. europaea* (part of the gene encoding for the ammonia monooxygenase enzyme), *nxrB* of *N. winogradskyi* (part of the gene encoding for the nitrite oxidoreductase enzyme), *nifH* of *A. communis* (part of the gene encoding for the nitrogenase enzyme), *ppk1* of *T. japonica* (part of the gene for the polyphosphate kinase enzyme involved in phosphate accumulation) and *sthA* of *S. montanus* (part of the gene for the glycosyl transferase enzyme, involved in sheath formation [46]) are publicly available and were used as input to the NCBI Primer-BLAST [47] software. The oligonucleotides from Primer-BLAST were selected according to the criteria postulated by Eurogentec’s qPCR guidelines [48] and were verified *in silico* using the OligoAnalyzer™ tool of IDT™. The specificity of the probes and primers was verified in the lab by means of PCR (polymerase chain reaction) and AGE (agarose gel electrophoresis) on different mixes of DNA extracted from the pure cultures. No interference was observed. The correct annealing location of every TaqMan probe was also verified by means of a PCR-AGE with the unlabeled probe as forward primer, matching the expected (shorter) amplicon. To generate a DNA template, the conditions in Table 1 were applied with DNA extracted from pure cultures of each individual strain and their corresponding primers at a final concentration of 300 nM. The PCR product was then separated on a 1.5 wt% agarose gel for 90 min at 90 V, cut out using a scalpel and cleaned up using a Qiagen PCR cleanup kit. The final DNA concentration was determined using a Qubit 1X assay (Invitrogen) and converted into copy numbers to use as standard template. However, simply generating the PCR product (after AGE verification), purifying it with the Qiagen™ QIAquick PCR Purification Kit, and then measuring the concentration spectrophotometrically using a NanoDrop™ also yielded satisfactory results at a much lower cost.

**Table 1:**
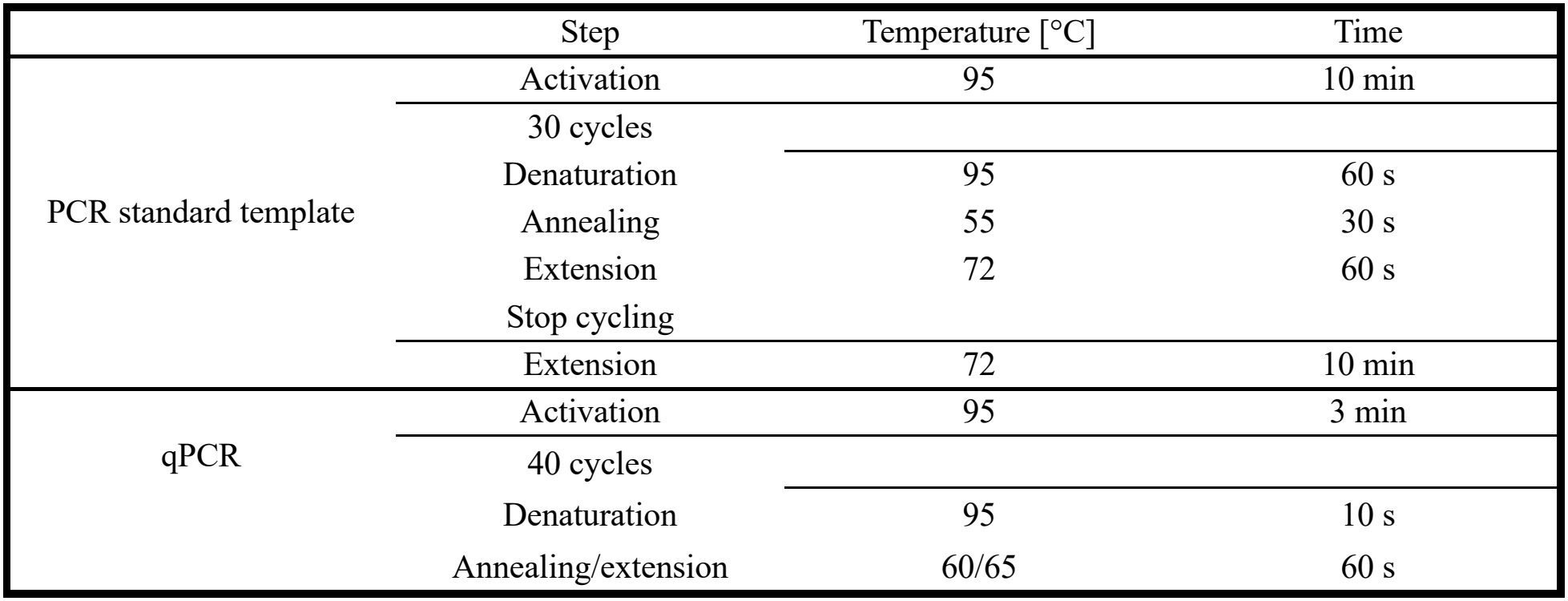
PCR and qPCR conditions.

|  | Step | Temperature [°C] | Time |
|---|---|---|---|
| PCR standard template | Activation | 95 | 10 min |
|  | 30 cycles |  |  |
|  | Denaturation | 95 | 60 s |
|  | Annealing | 55 | 30 s |
|  | Extension | 72 | 60 s |
|  | Stop cycling |  |  |
|  | Extension | 72 | 10 min |
| qPCR | Activation | 95 | 3 min |
|  | 40 cycles |  |  |
|  | Denaturation | 95 | 10 s |
|  | Annealing/extension | 60/65 | 60 s |

For qPCR, probe and primer concentrations were kept at 200 nM, except for the AOB qPCR probes (primers 900 nM, probe 250 nM, according to the mix applied by Orschler et al. [49]). The qPCR conditions are detailed in Table 1. Initial SYBR Green (Thermo Scientific ABsolute qPCR Mix) assays for validation were performed as described by [50]. All samples were run in multiplex (FAM, JOE, ROX) TaqMan assays on a Rotor Gene Q (Qiagen) using Takyon 2X MasterMix (Eurogentec) in triplicate. Two biological replicates were run unless specified otherwise. Tenfold dilutions of the extracted DNA samples were also analyzed to verify the absence of inhibitory effects in the PCR reaction. In terms of qPCR results for the five-species coculture runs, the Rotor Gene Q (Qiagen) offers four channels for fluorescence detection in multiplex assays. Therefore, all samples had to be run twice to be able to quantify all species. The multiplexed reactions consisted of either FAM and JOE fluorophores measuring AOB and NOB or FAM and JOE fluorophores measuring PAO and FIL. As an extra consistency check between these runs, amplification reactions targeting *A. communis* (ROX fluorophore) were included twice.

### Metabolite measurement

All samples for extracellular metabolites were sterile-filtered using Filtropur 0.22 µm syringe filters. Anions and cations were determined by ion chromatography (IC) using conductivity detection. The anion IC (Metrohm Eco IC) was equipped with a chemical suppressor (regenerated with 500 mM H_2_SO_4_ and 500 mM oxalic acid), a Metrosep A Supp 17-250/4.0 column, and eluent containing 0.2 mM NaHCO_3_ and 5 mM Na_2_CO_3_. Another Metrohm Eco IC was connected in series for the simultaneous analysis of cations in the same sample, using a Metrosep C6-100/4.0 column and eluent containing 1.7 mM HNO_3_ and 1.5 mM dipicolinic acid. Both systems had a 10 µL sample loop and a quantification limit of 0.5 mg/L. Glucose, acetate and lactic acid concentrations were measured on an Agilent 1200 HPLC, fitted with a Aminex HPX-87 column (40°C), UV and refractive index detectors, and 5 mM H_2_SO_4_ as eluent (0.6 mL/min and 20 µL injection volume).

### Data processing

All images were processed in Fiji [51]. Statistical analysis was performed using SciPy 1.8.0 (Python 3.9) [52]. All error bars in linear coordinates indicate µ±σ, with µ the sample mean and σ^2^ the variance of three biological replicates unless specified otherwise. For logarithmic scales (i.e., for cell and copy numbers), the error bars show the parameters of the lognormal distribution [53], with µ and σ^2^ the mean and variance of the variable’s natural logarithm, as follows:

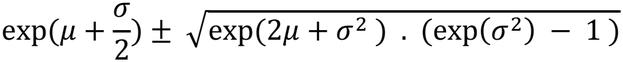

## Results

### Five-species coculture Experiment I

#### Presence and metabolic activity of all species

In a first experimental run, the different species were grown together in the CC5 medium. All species were inoculated from precultures into the reactor. AOB and NOB were already precultured together to provide a synergetic advantage during acclimatization [54]. The reactor was first operated in batch modus (without and with gas cycling, i.e., anaerobic/aerobic/anoxic conditions) and subsequently in sequencing batch modus, as visualized in Figure 1. The gas cycling sequence of anaerobic/ anoxic/aerobic phase (the latter preceded by extra carbon spiking) was selected to enable a careful control and decoupling of all metabolic activities in the context of carbon, nitrogen and phosphorus removal.

**Figure 1:**
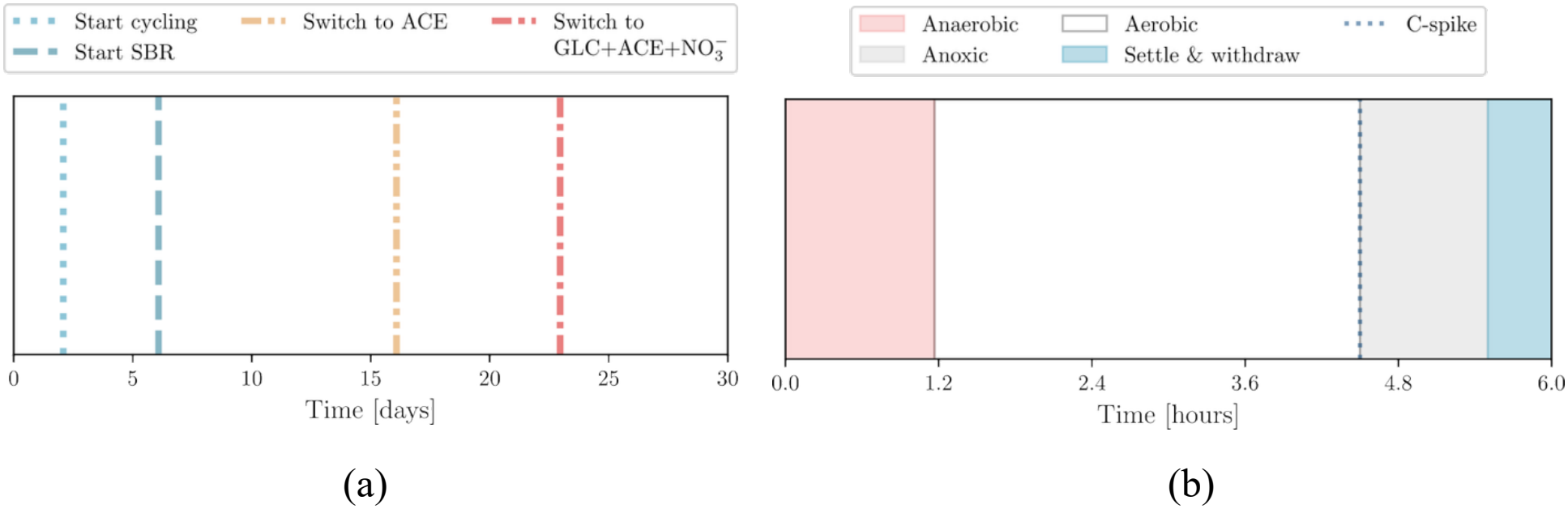
Overview of the reactor phases in the five-species coculture experiment in CC5 medium. (a) depicts an overview of the complete experiment, while (b) illustrates one SBR cycle. The switches in feed concern the secondary ‘C-spike’ solution, and not the primary medium (GLC = glucose, ACE = acetate).

In terms of species composition, Figure 2a shows the qPCR results of this batch phase. At the start, all species were inoculated at a target OD_600_ value of 0.005, leading to a copy number of ∼10^4^ copies µL^-1^, except for the filamentous biomass (taken from a shaken preculture). Over time, strong growth of *A. communis* (DEN) and *N. europaea* (AOB) were observed. The copy number corresponding to *N. winogradskyi* (NOB) remained practically constant, while the filament (*S. montanus*) steadily decreased. The PAO (*T. japonica*) copy number lowered with a factor 10 in just 2 days, but afterwards increased, approximately after the gas cycling regime (anaerobic/aerobic/anoxic conditions) was initiated. During this batch phase of the experiment, nitrification starts up almost immediately. Once the PAO catches up around day four, glucose is transformed into acetate and denitrification of the formed nitrate into nitrite occurs. The phosphate decrease (ΔP= 10 mg-P/L) merely accounts for cell growth and not luxury uptake (Figure S1e).

**Figure 2:**
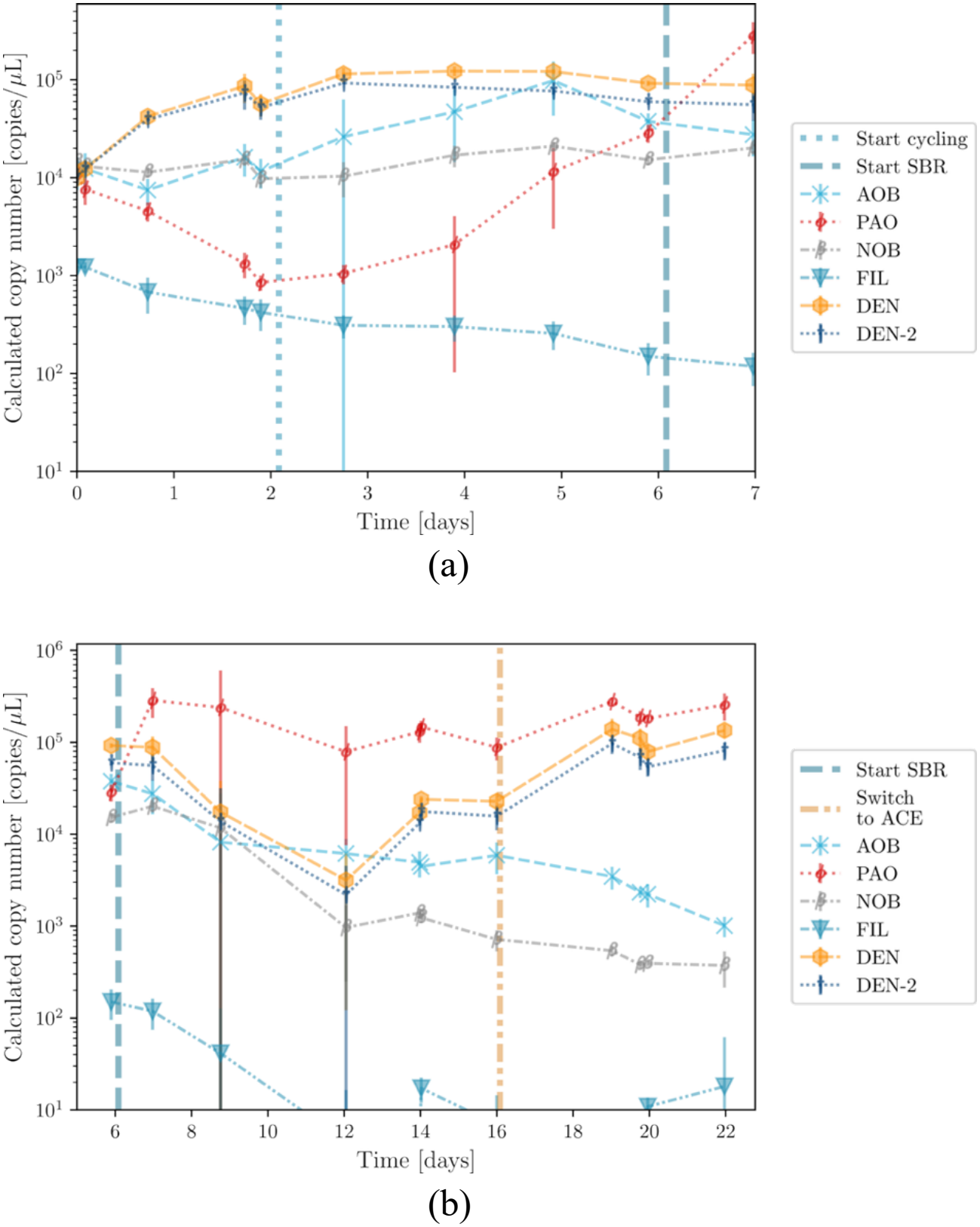
qPCR results during (a) the batch phase and (b) the SBR continuation of the experiment. The DEN-2 samples are replicate runs of amplification reactions targeting *A. communis* (ROX fluorophore), but mulitplexed with either FAM and JOE fluorophores targeting AOB and NOB (indicated as ‘DEN’), or PAO and FIL (indicated as ‘DEN-2’). Their overlap indicates that both runs/groups are comparable. The switch in feed concerns the secondary ‘C-spike’ solution, and not the primary medium (ACE = acetate).

As soon as the liquid cycling regime started (true SBR mode), all species except *T. japonica* (PAO) decreased in copy number (see Figure 2b). Over the course of a few days, *S. montanus* (FIL) was even completely washed out. *A. communis* (DEN) dropped (∼1.5 decade) as well but managed to recover and rejoin *T. japonica* as the dominant species in the reactor over the course of 10 days, confirmed by the two separate qPCR runs denoted with DEN and DEN-2. After 16 days, the carbon source in the spiking solution was switched from glucose to acetate, which resulted in an increased abundance of DEN, consistent with its inability to utilize glucose as a growth substrate. Regarding the nitrifiers (AOB and NOB), their copy numbers decreased once the SBR regime started, but they remained detectable throughout the whole rum. After 22 days of incubation, a copy number ratio of around 1:100 was reached for autotrophs:heterotrophs. qPCR results for the diluted samples (to check for inhibition) show similar profiles for the bacteria over time (see Figure S2), indicating that qPCR inhibition was negligible.

Metabolically, the results in Figure 3 indicate the loss of nitrification, potentially linked to the decrease of nitrifier biomass over a timespan of several days but, as will be explained later, probably also linked to severe dissolved oxygen competition. Note that theoretically, the maximum nitrate concentration obtained in every cycle is around 6 mg-N L^-1^, if all the ammonium from the feed would be converted. Plots for individual replicates and the other metabolites (glucose, acetate and phosphate) can be found in Figures S3-S7. Glucose is fermented to acetate in the anaerobic phase and further consumed in the aerobic phase. Acetate emerges during the anaerobic phase, is consumed during the aerobic phase. When nitrate production has ceased and the anoxic phase has been transformed into an anaerobic phase, acetate re-emerges during that phase after the administration of the glucose spike (cf. Figures S6-S7).

**Figure 3:**
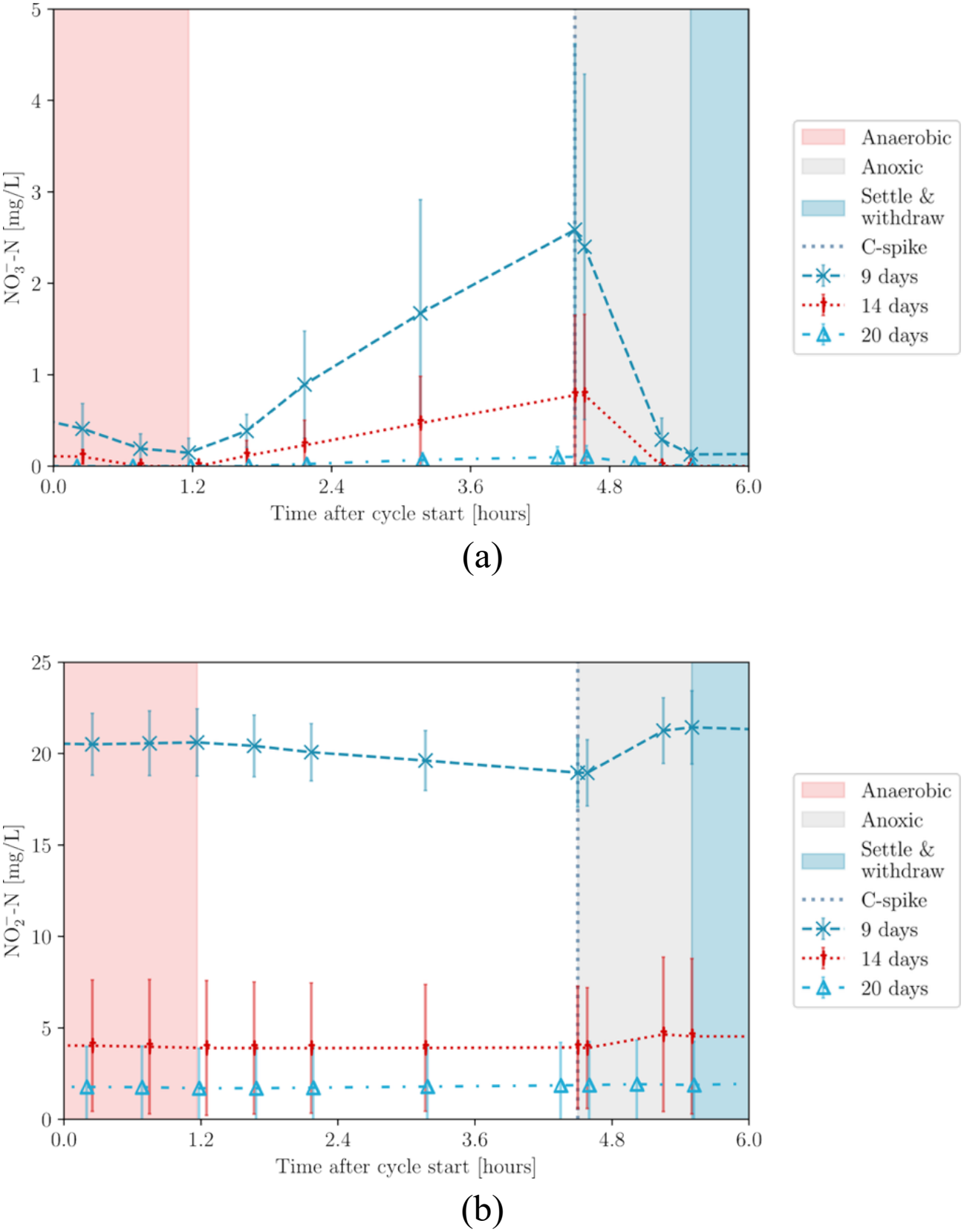
Mean nitrate (a) and nitrite (b) profiles for the four biological replicates in Experiment I. While the spread is relatively large, a similar decline in nitrate formation was observed in all four reactors (see Figure S3 and S4). The initial high nitrite concentration is due to incomplete removal during the preceding batch phase (cf. Figure S1).

In the final part of the experiment, nitrate was added to the spiking solution which also contained then 1000 mg L^-1^ of acetate and 1000 mg L^-1^ of glucose (cf. Figure 1a), to assess the denitrification ability of the heterotrophic biomass. Due to manual switching, two replicates were lost, but the remaining two reactors are still included in Figures 4–5. These figures illustrate an incomplete denitrification with nitrite accumulation. The C:N ratio of the spiking solution might have been too limiting and/or a longer acclimatization period would be needed to remove the nitrite as well. The latter scenario is very plausible because the nitrite that accumulated during the preceding batch phase, was only gradually lowered during the SBR mode period (Figure 3b). The observed net acetate production and the nitrite accumulation point to a high *T. japonica* activity. The DEN *A. communis* is required for the further denitrification of nitrite and might need more time. No phosphate cycling was observed in any phase.

**Figure 4:**
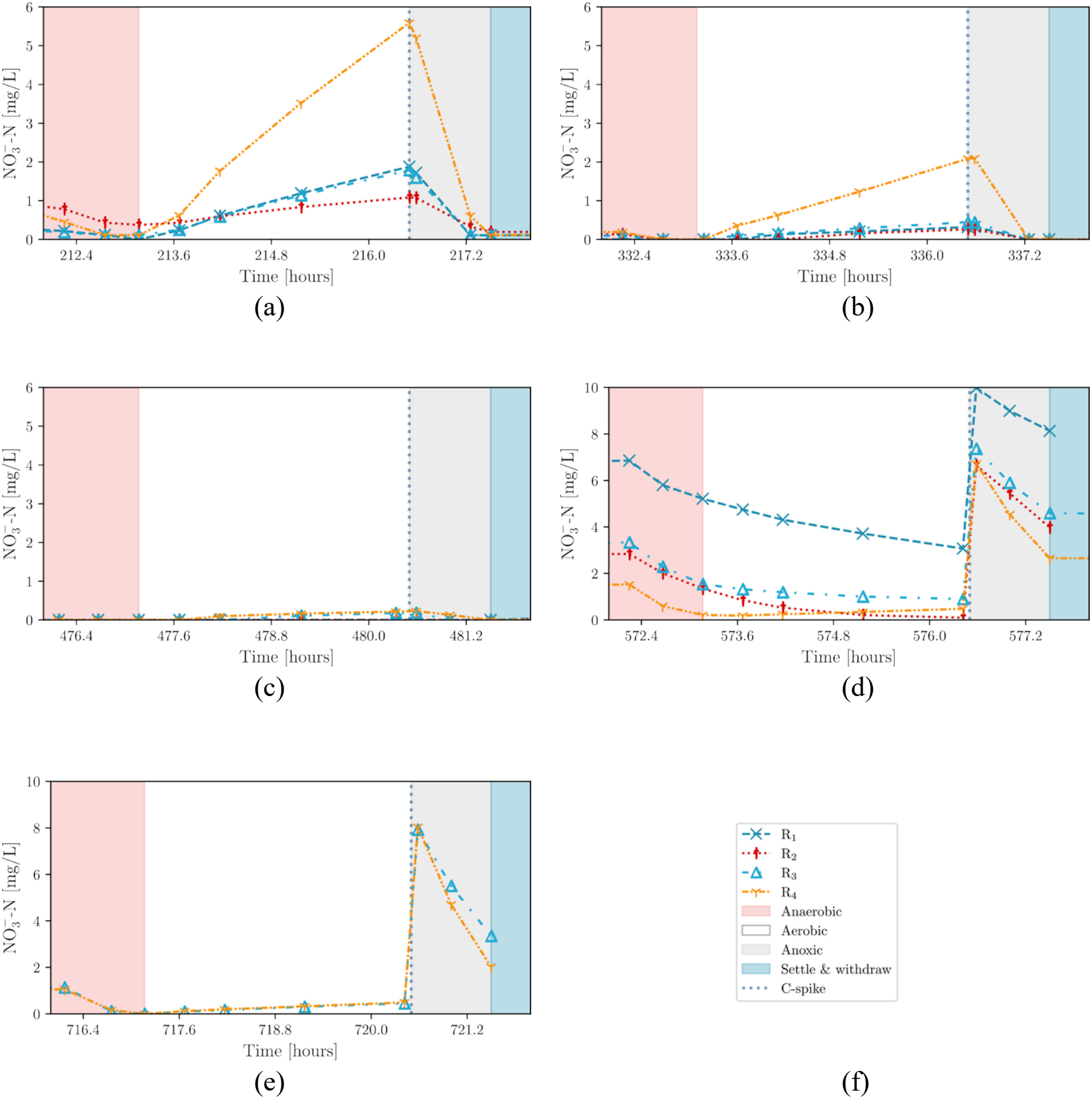
Nitrate concentrations in the four biological replicates during Experiment I, throughout complete SBR cycles after (a) 9 days, (b) 14 days, (c) 20 days, (d) 24 days and (e) 30 days. Panel (f) presents the legend. Panels (d) and (e) show results where nitrate was added to the spiking solution (y-axis range up to 10 mg-N/L).

**Figure 5:**
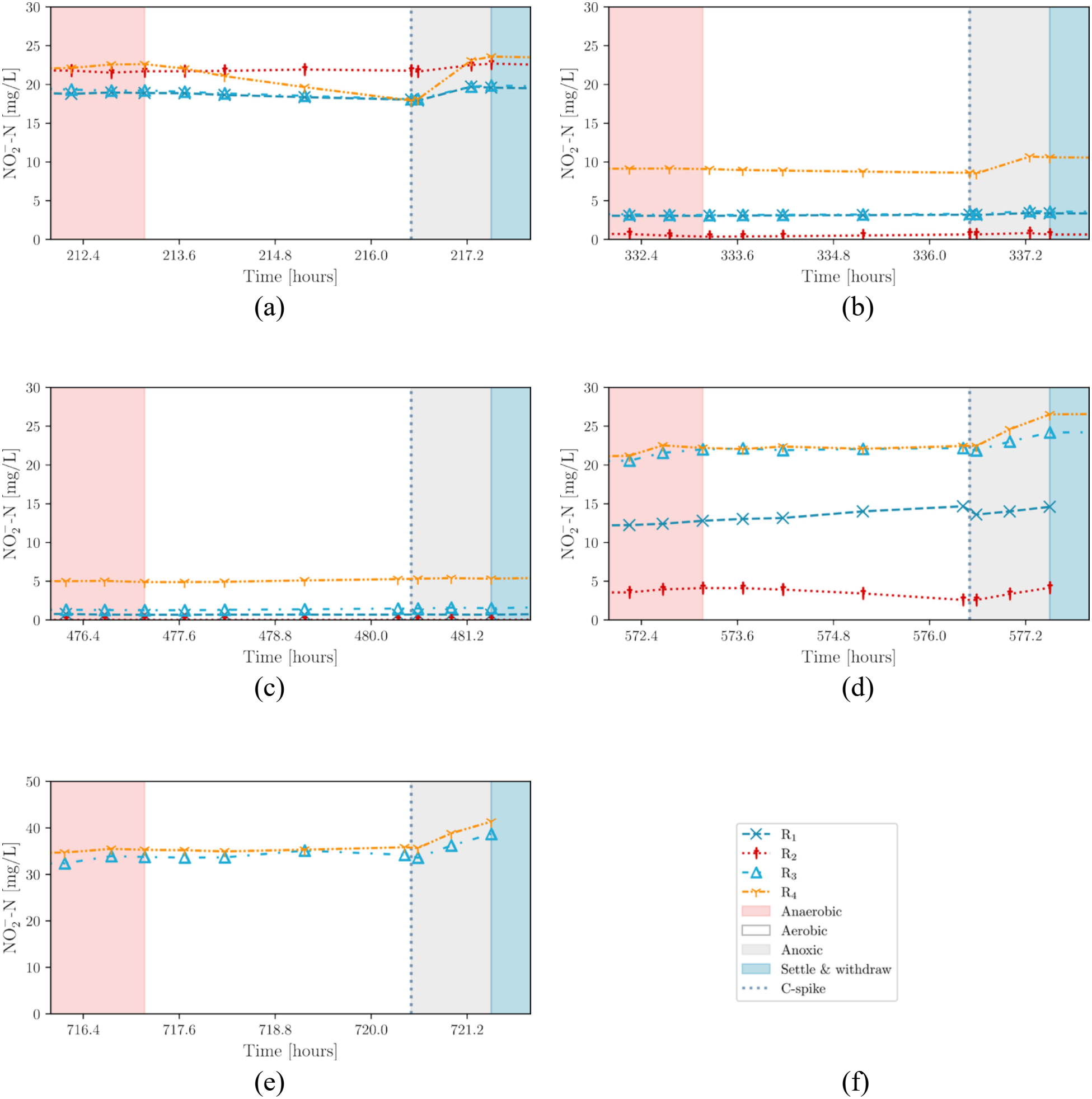
Nitrite concentrations in the four biological replicates during Experiment I, throughout complete SBR cycles after (a) 9 days, (b) 14 days, (c) 20 days, (d) 24 days and (e) 30 days. Panel (f) presents the legend. Panels (d) and (e) show results where nitrate was added to the spiking solution.

To obtain more insights into which organisms were mainly selected for by the applied SBR conditions, two samples were taken from the reactors for qPCR analysis: one was processed immediately, while the other was allowed to settle for 30 min before processing the settled fraction and the supernatant separately. The result in Figure 6 suggests that DEN and NOB were omnipresent, while the AOB was mainly found in the supernatant. Given the individual granule-like cluster formation by the PAO in pure culture, its increase in copy number in the settled fraction indicates that this feature is conserved in the coculture SBR. Since the PAO forms these well-settling granules, it is also expected to have a large competitive advantage over the filamentous organism FIL. The results seem to indicate that the remaining traces of filament are part of settling aggregates. However, the measured abundances were close to the qPCR detection limit and should therefore be interpreted with caution.

**Figure 6:**
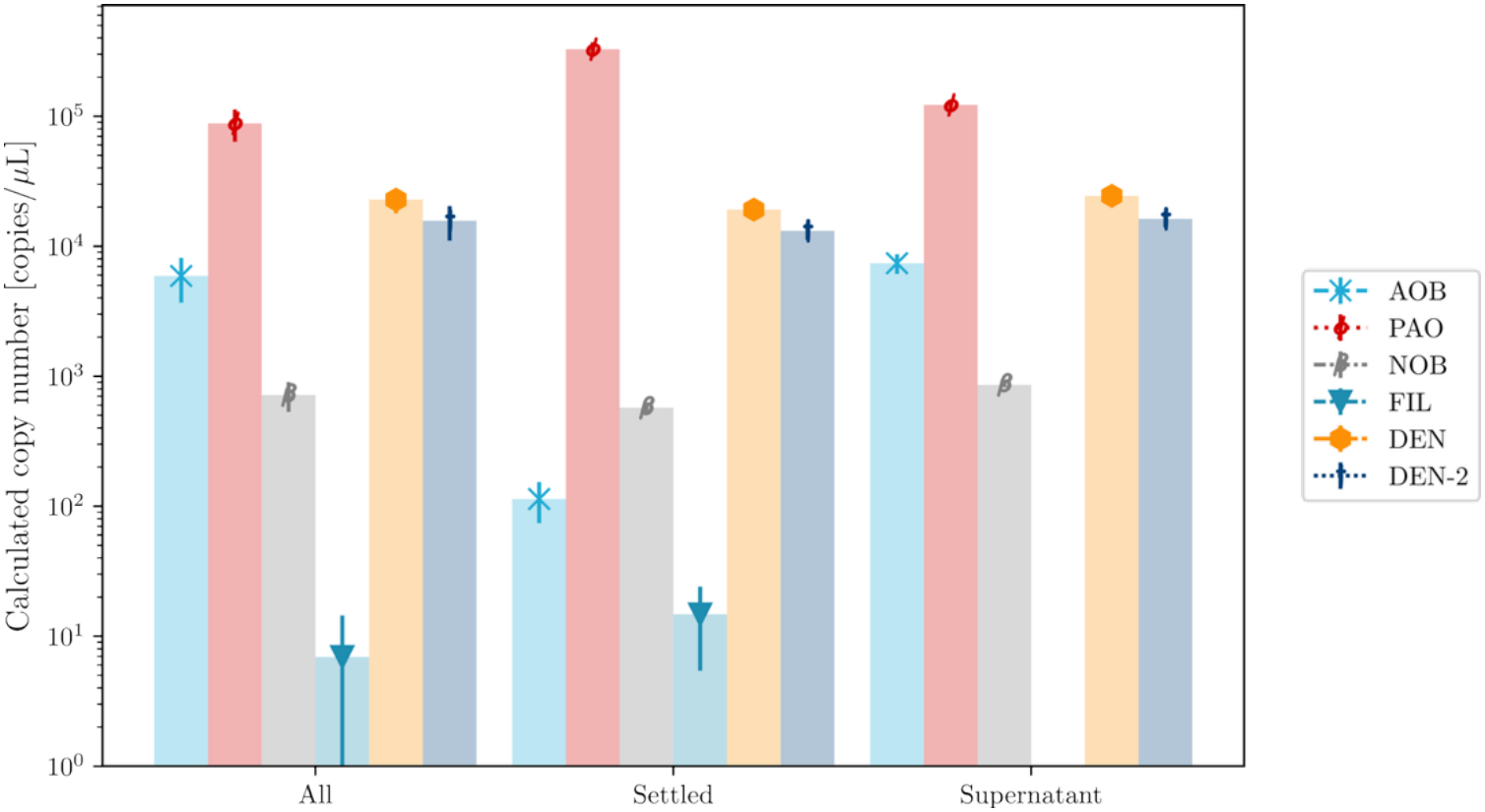
qPCR results for a settling test after 16 days of operation in Experiment I. The data shows a qPCR result of samples from the mixed reactor content (‘all’), as well as from a replicate sample that was first allowed to settle for 30 min before processing the ‘settled’ fraction and ‘supernatant’ separately.

It is important to highlight that biofilm formation in the reactor should not be underestimated. Figure 7a shows an example of the light-colored aggregates growing on both the sampling and feeding ports during the timespan of the experiment. At the end of the experiment, the biofilm was scraped off and processed for qPCR analysis, leading to the profile in Figure 7b. Interestingly, while *A. communis* was expected to be the main constituent of the biofilm (both due to the color and the fact that it produces a lot of extracellular polymers [11]), all remaining species were found in the biofilm as well, in similar ratios as present in the supernatant.

**Figure 7:**
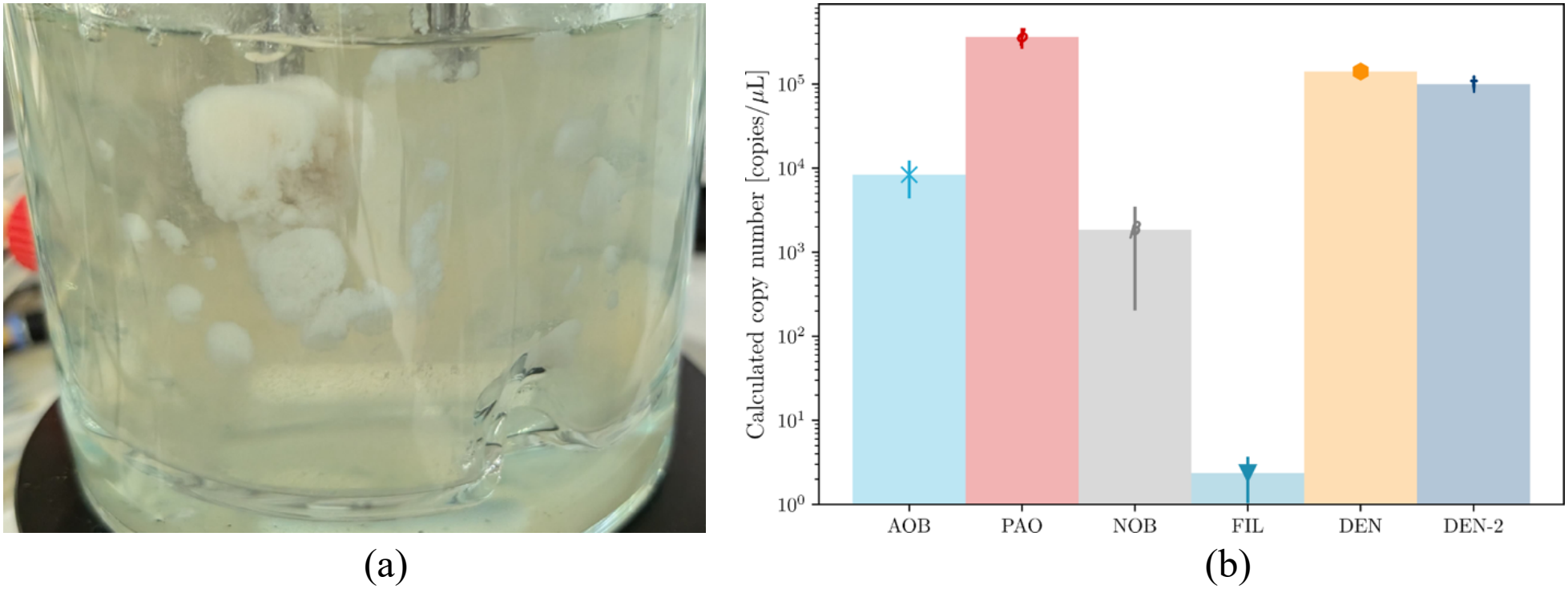
Biofilm formation in the reactors during Experiment I. Panel (a) shows the biofilm on stainless-steel tubes inside a reactor after 16 days of operation. Panel (b) shows the qPCR results of the collected biofilm at the end of Experiment I.

#### Structural interactions

Coculture aggregation interactions were mainly studied microscopically. To study the filaments, brightfield images were found to be more suitable than phase-contrast alternatives, because the former allows for easier focusing and yields more defined edges for this type of sample. The main reason is the shorter minimum exposure time needed for the brightfield images, which leads to less blur, if there is movement of the sample. Figure 8 shows attachment of *A. communis* (DEN) biomass to the filamentous backbone. Granules of *T. japonica* (PAO) seem to randomly get caught in the threaded structure and remain in place. Confirming the qPCR results above, filaments were not observed microscopically any more after prolonged incubation. After 7 days, an overall aggregate size of around 40 µm (based on SYTO9 signal) was observed. After 14 days of growth, large opaque aggregates were present (see Figure 9). Notably, at the end of the experiment, many typical *A. communis* (DEN) dominated ‘flocs’ could be found as well (see Figure 10).

**Figure 8:**
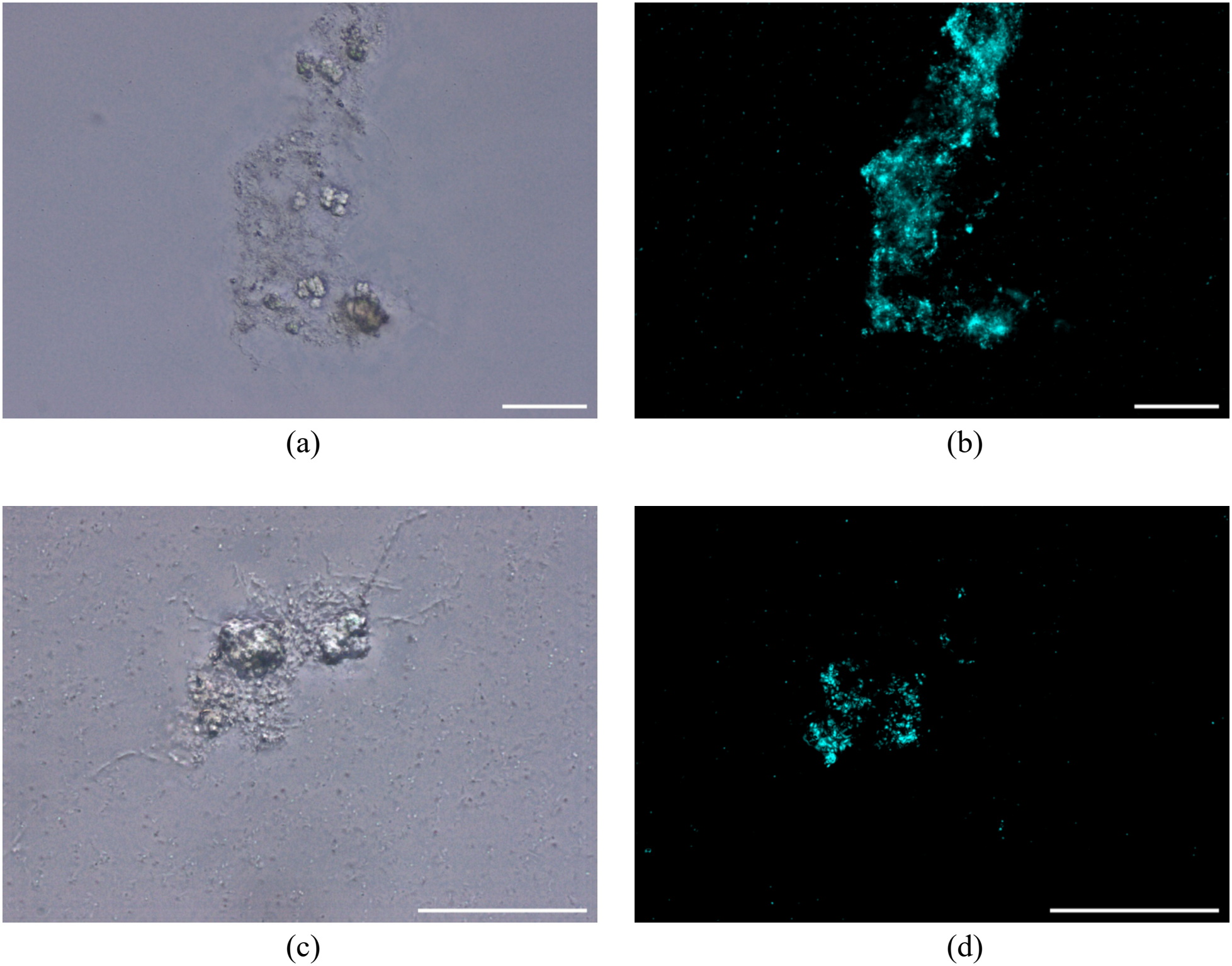
Extended depth of field projections of Z stacks of (a,c) brightfield images, and (b,d) fluorescent signals of mScarlet-I (cyan, *A. communis*). The results visualize an aggregate containing filaments, attached *A. communis* (DEN), and embedded *T. japonica* (PAO) granules after 5 days of incubation in Experiment I. Scale bars indicate 50 µm.

**Figure 9:**
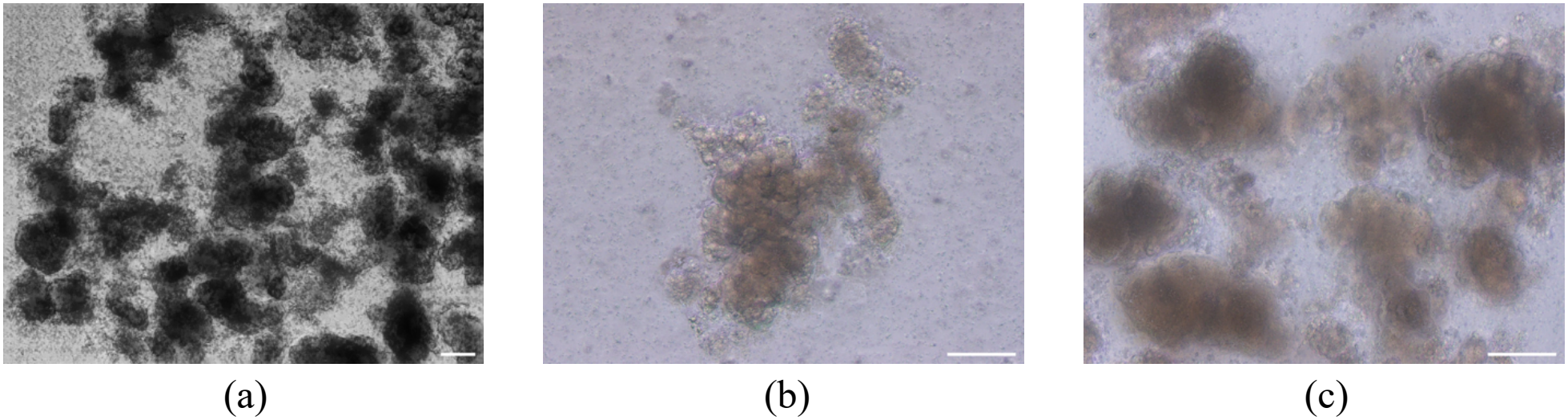
Extended depth of field projections of Z stacks of (a) phase-contrast and (b,c) brightfield images, showing large and opaque aggregates after 14 days of reactor operation in Experiment I. Scale bars indicate 50 µm.

**Figure 10:**
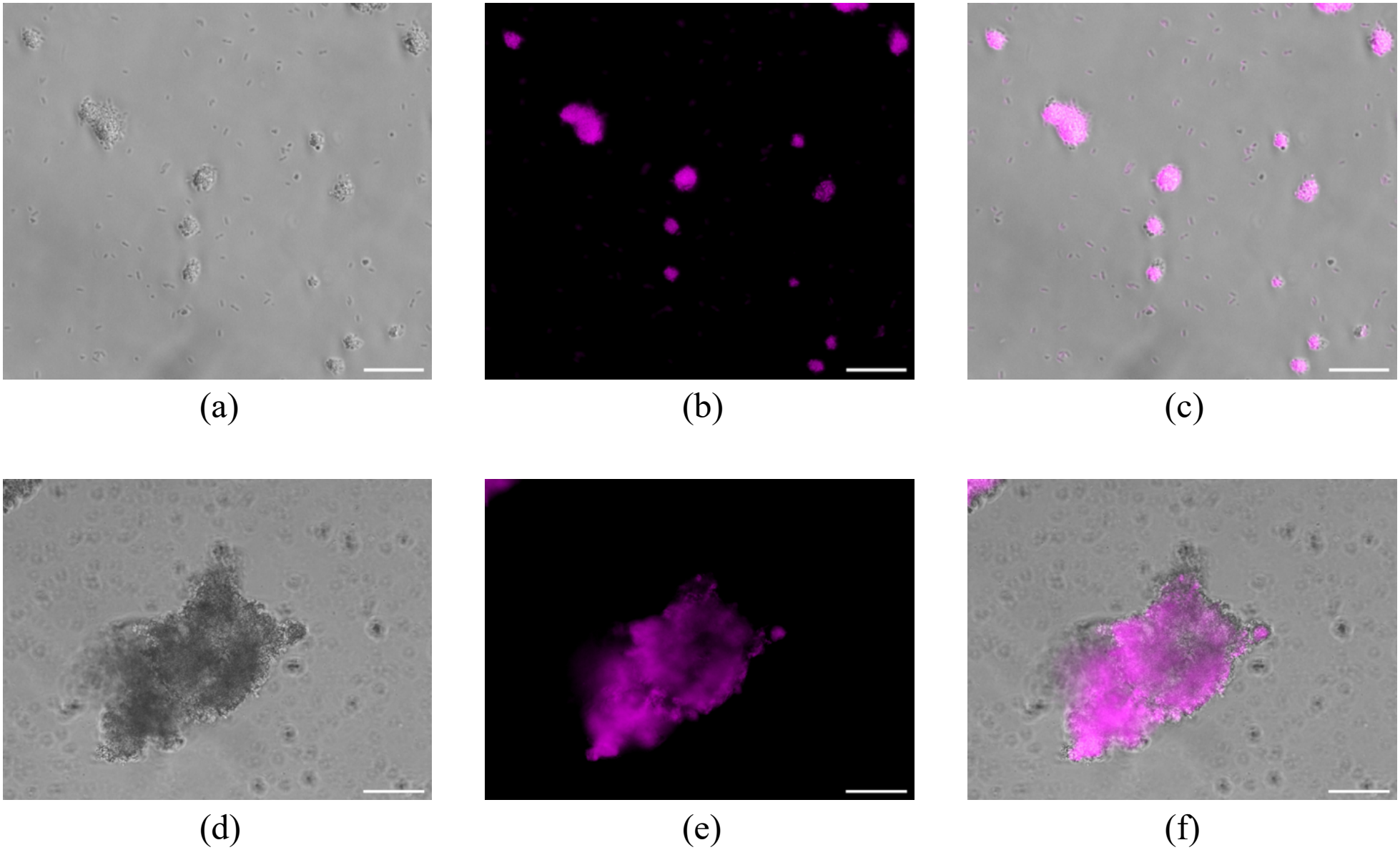
Microscopic images of typical *A. communis* dominated flocs in (a,d) phase-contrast, (b,e) fluorescent (magenta, mScarlet-I), and (c,f) overlay channels. The top row contains examples of typical initial colony formation, while the bottom row is an example of a ‘mature’ *A. communis* dominated aggregate at the end of Experiment I. Scale bars indicate (a-c) 20 µm and (d-f) 50 µm.

While the initial reactor run established a starting point for coculturing the five species, the subsequent efforts focused on preventing the washout of the filamentous biomass. Shear sensitivity may have contributed to the washout of *S. montanus* in this experiment. In addition, the loss of nitrification should be prevented or better understood.

### Five species coculture Experiment II: preventing filament wash-out

#### Presence and metabolic activity of all species

To cope with the washout of filamentous biomass that was previously encountered, a new five-species coculture experiment was set up with a head-start environment for the filamentous organism in mind. Especially its shear sensitivity was considered, and the medium and inoculum were adapted accordingly. Hence, the second coculture reactor was operated using MSTW medium, as it supported good filament growth while preventing foam formation. A spiking solution containing 6.9 mM (1240 mg/L) glucose and 21 mM (1240 mg/L) acetate (leading to a COD:N of 5:1, to promote complete denitrification) was applied, with the same cycling conditions as in Experiment I.

The target inoculum density and conditions were kept the same (OD = 0.005) for every species, except for the filament, which was inoculated at a higher density (OD = 0.015) and from a static preculture. To further limit the shear forces on the filament, the reactor was only actively stirred during feeding, spiking, and sampling of the reactor. As soon as the aeration system was turned on, the reactor content was passively mixed by the gas bubbles for ∼95 % of the cycle time. Anaerobic/aerobic/anoxic gas cycling was initiated after 4 days. After the initial batch phase, the SBR mode was started at the 12 days mark.

The complete qPCR results of Experiment II are shown in Figure 11. Results of the dilution test can be found in Figure S8 and showed no PCR inhibition. Note that while the inocula of *N. europaea* (AOB), *N. winogradskyi* (NOB) and *T. japonica* (PAO) are like Experiment I (∼10^4^ copies/µL), the inocula of both the *S. montanus* (FIL) and A. *communis* (DEN) were a lot higher, which was for the latter not intended. Zooming into the batch phase of the experiment, again an initial drop in *T. japonica* (PAO) copy number is observed, with a subsequent recovery and strong growth after the start of the gas cycling regime (cf. Experiment I). *N. europaea* (AOB), *N. winogradskyi* (NOB) and *A. communis* (DEN) all show good growth. Note that *A. communis* already reaches a maximum around 4–6 days and declines afterwards. The filamentous copy number slowly decreased without any observable growth. Next, during the transient SBR phase, AOB, NOB and FIL decreased in copy number, while PAO and DEN increased. Finally, a stable operation phase is reached at around 22 days, where all five species coexist at approximately constant concentrations. PAO and DEN are the most abundant species, with again a ratio of around 1:100 autotrophs:heterotrophs (cf. Experiment I). Nevertheless, in the steady-state shown here, the NOB versus AOB copy number is around 1:4-10. This ratio is lower than the one found in Experiment I, though the spread in AOB copy number is larger in Experiment II.

**Figure 11:**
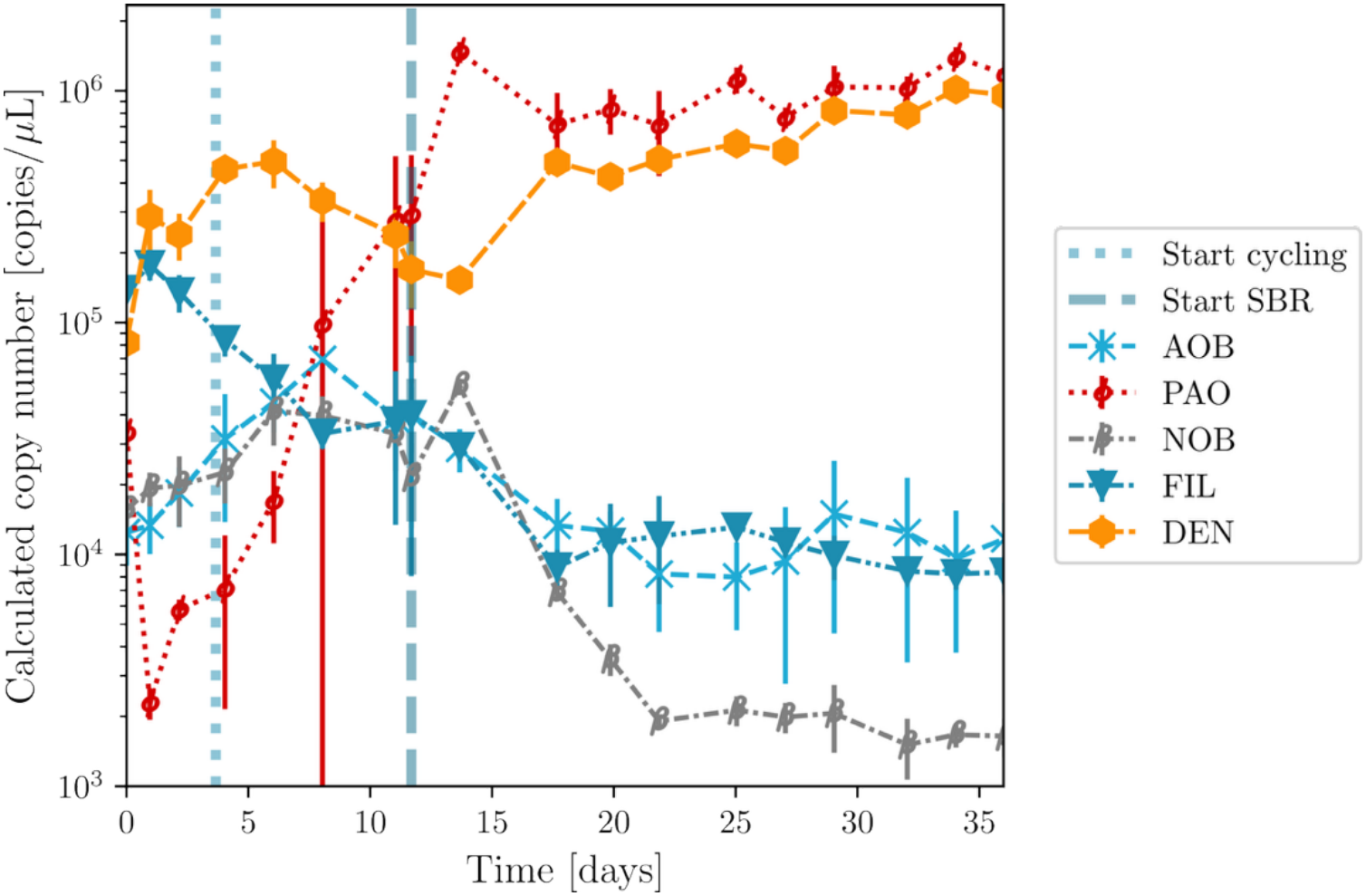
qPCR results showing all data for the Experiment II coculture experiment.

In terms of metabolites (Figure S9), the initial aerobic batch phase exhibited again an immediate start of the nitrification (cf. Experiment I). One reactor (R3) had a non-aerated startup phase due to a disconnected aeration stone and therefore already exhibited denitrification in the batch phase due to the small initial amount of nitrate present, inducing anoxic conditions. Glucose uptake was faster than in Experiment I and less net production of acetate was observed, indicating a combined high *T. japonica* and *A. communis* activity. The latter is witnessed by a lack of nitrite accumulation (for R1, R2 and R4), indicating full denitrification and can be explained by the higher inoculation of *A. communis*. Phosphate consumption could again only be attributed to growth (ΔP= 10 mg-P/L).

Once the SBR phase had started (Figures S10-S16), glucose is partially fermented to acetate in the anaerobic phase, and further almost fully consumed during the aerobic phase. The glucose in the C-spike before the anoxic phase is immediately consumed. The acetate in the C-spike is partially used in the denitrification phase, is increasing during the anaerobic fermentation and is further consumed during the aerobic phase, as shown in Figures S15 and S16. Unfortunately, for the nitrification activity and therefore nitrate production, Figure 12 (as an example of one of the replicates) presents similar patterns as in Experiment I with decreasing activity over time. Interestingly, the reactor with the anaerobic startup phase did show nitrification activity when aeration resumed at the start of the SBR phase. Nevertheless, nitrification was lost almost immediately afterwards, instead of a gradual washout as observed for the other reactors. As in Experiment I, the nitrite concentrations gradually decreased over time. Regardless of the phase, no phosphate cycling was observed (as shown in Figure S14).

**Figure 12:**
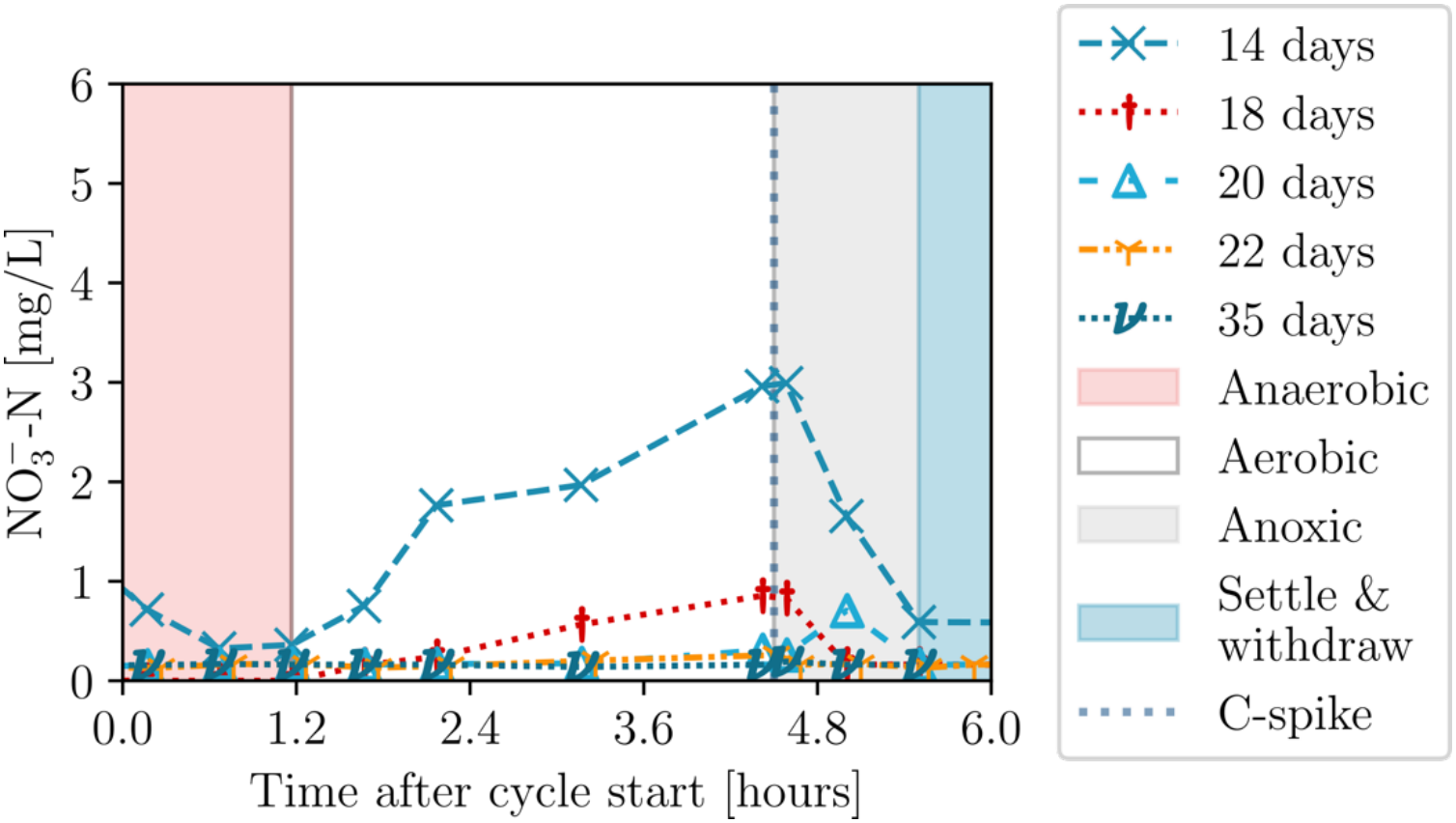
Nitrate measurements for one of the biological replicates of Experiment II over time.

Important to stress here is that like Experiment I, biofilm formation was observed on the reactor ports. The same sticky matter started accumulating on the aeration stone as well. The biofilm formation was further reinforced by the lack of active mixing. As a result, the flow rate of air diminished over time, even when the off-gas filter was replaced to lower/reset the back pressure of the filter. This lower dissolved oxygen (DO) concentration (which was, unfortunately, not measured), will have impacted the nitrifier (and filament) activity by introducing severe oxygen scarcity, since the flow rate steadily declined below 1 vvm.

### Structural interactions

Microscopically, qualitative images of the reactor content were taken, with similar observations to Experiment I in terms of coculture attachment. However, the lack of active mixing did lead to the formation of more open and loosely attached aggregates. Figure 13 presents brightfield projections and their corresponding mScarlet-I fluorescence signals, illustrating the attachment of *A. communis* (mScarlet-I-positive) and *T. japonica* (large, mScarlet-I-negative aggregates) to filamentous biomass. For reference, Figure S17 provides an overview picture of the reactor content in a well plate, emphasizing these loosely attached structures. Finally, Figure 14 presents extended depth-of-field projections of confocal Z stacks, providing more defined fluorescence signals compared to the widefield images. Again, large granule-like regions with SYTO9-positive and mScarlet-I negative signals were observed, indicating the presence of *T. japonica* clusters in the aggregates. Smaller aggregates displaying SYTO9-positive and mScarlet-I-negative fluorescence signals were also observed and are likely to represent nitrifying colonies.

**Figure 13:**
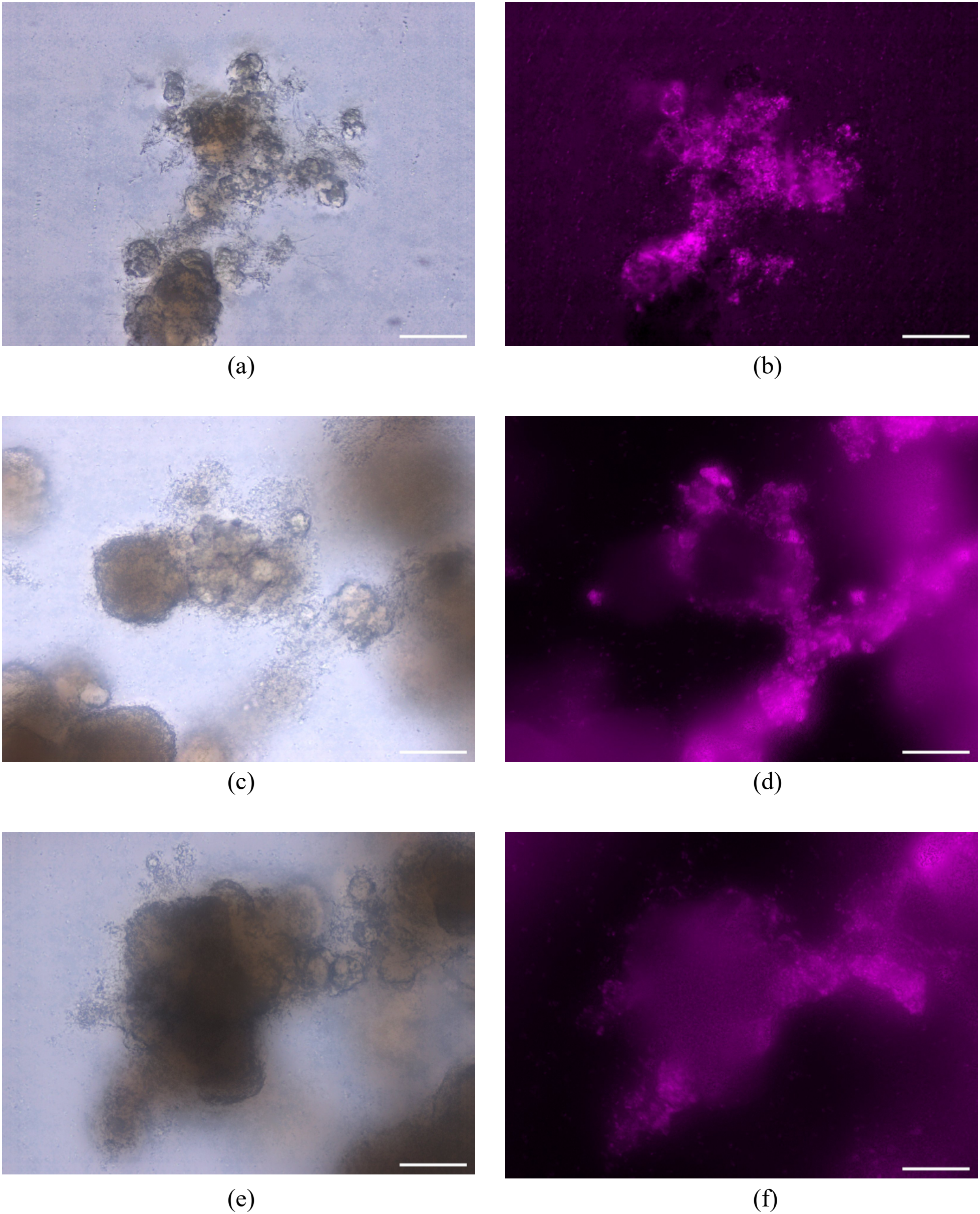
Extended depth of field projections of Z-stacks of (a,c) brightfield images and (b,d) corresponding mScarlet-I fluorescence signals, highlighting the formation of loosely attached aggregates containing all characteristic heterotroph structures after (a,b) 12 days and (c-f) 14 days in Experiment II. Scale bars indicate 50 µm.

**Figure 14:**
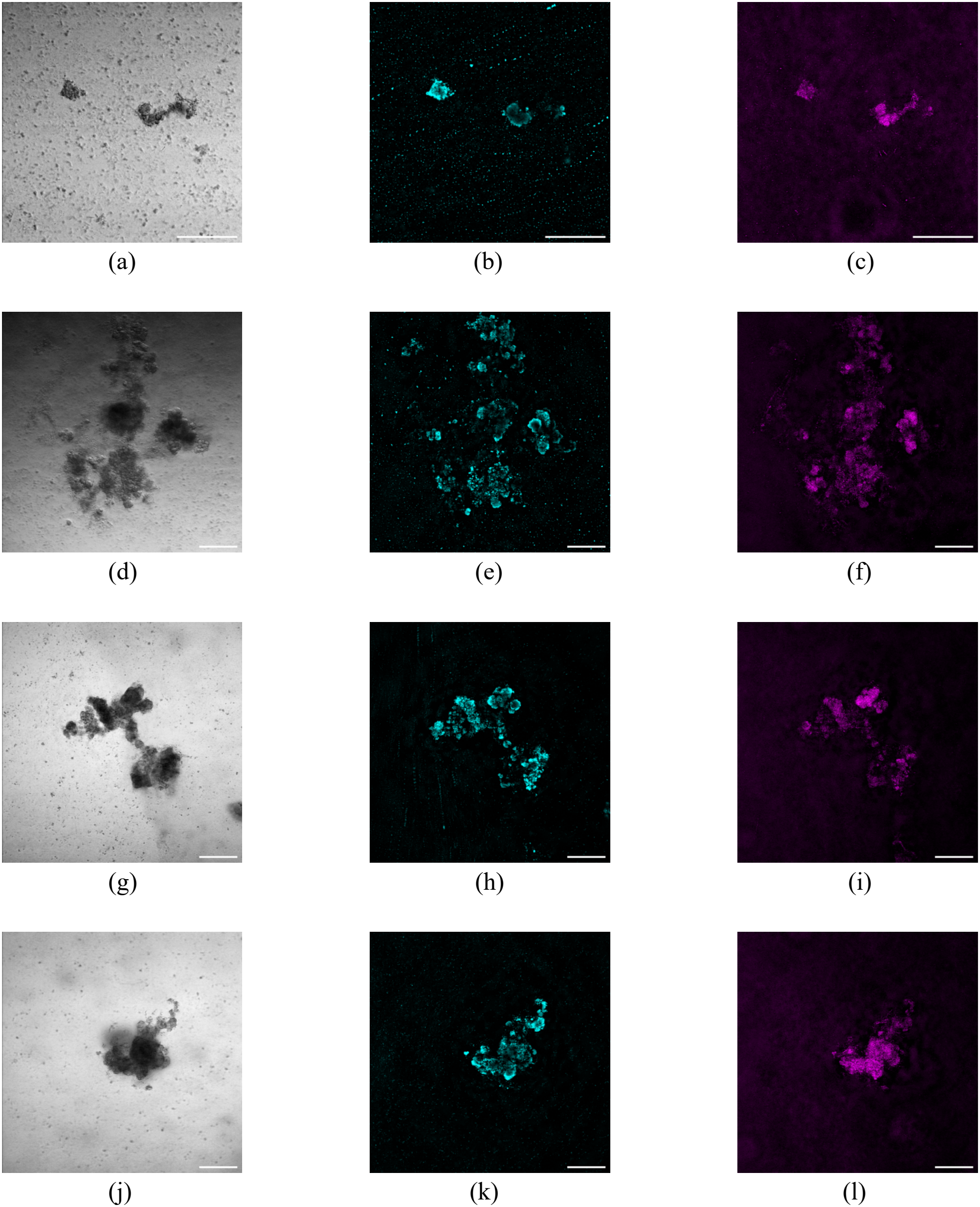
Extended depth of field projections of confocal Z-stacks. The first column indicates brightfield-like images, while the fluorescent signals in the second and last column show SYTO9 (cyan, all biomass) and mScarlet-I (magenta, *A. communis*). Images were taken after 12 days of incubation, and scale bars indicate 50 µm.

## Discussion

### Activated sludge model

The results from this research demonstrate the feasibility and reproducibility (through two experimental runs with 4 biological replicates) of obtaining a stable five-species consortium containing relevant activated sludge species, despite their differing growth characteristics and metabolic traits. The results from Experiment II indicate that tuning the operational conditions (in this case, shear stress) was crucial for achieving this stability and community balance. The structural requirement of aggregation was achieved and therefore showed that the combination of a filament (*S. montanus*) with a known EPS producer (*A. communis*) is a good starting point for promoting bioflocculation in synthetic communities. The functional requirements, more specifically C-, N- and P-removal, were not fully achieved, but can most likely be resolved by preventing the oxygen limitations due to fouling and including a different PAO species instead of *T. japonica*.

### Nitrifiers

Notably, while the nitrification activity as such was lost over time in all SBR experiments, the nitrifiers were still present in the reactors at the end of operation, as shown by the qPCR data. The NOB:AOB copy number ratio was found to be between 1:3 and 1:10, which is within reasonable agreement with the results of Pérez et al. [27], who found a value of ∼1:4 in their coculture experiments. Furthermore, a copy-number ratio of around 1:100 (autotrophs:heterotrophs) was observed at the end of the experiments, which is consistent with values typically observed in a real activated sludge floc [124]. In true continuous operation (i.e., no sequences of feeding/withdrawal as investigated here, but rather a constant in- and outflow), the species would theoretically not wash out given that their observed maximum specific growth rates in pure culture experiments were higher than the applied dilution rate of 0.5 d^−1^. However, in the SBR applied here, a more dynamic environment in terms of aeration was expected to lead to a lower effective growth rate and therefore potential washout.

The lack of nitrification activity raises questions about the viability and activity of the nitrifiers in the later stages of the reactor runs. Several explanations are possible. One is that the DNA, consistently detected by qPCR, originates from non-viable cells rather than an active microbial population. This scenario is plausible because the clogged aerators are likely to cause oxygen limitation within the center of the flocs, potentially leading to cell death. Furthermore, the large quantities of extracellular polymeric substances (EPS) produced in the system may protect cellular and extracellular DNA from degradation, resulting in its prolonged persistence and continued detection by qPCR.

Secondly, the nitrifying cells may persist in a dormant state and therefore survive for a long time requiring only minimal maintenance energy. In this scenario, the cells would not actively grow and would only avoid washout by remaining embedded within the aggregates formed in the reactors. Unpublished data support this hypothesis, showing that a fraction of AOB and NOB co-cultures maintained in a reactor-mimicking medium remained viable after four weeks under anaerobic conditions, as confirmed by SYTO9/PI live-dead staining. No detectable growth or metabolic activity was observed, suggesting that these cells persisted in a metabolically inactive or highly reduced state.

Thirdly, an alternative metabolism, that is independent of oxygen, may be activated under the oxygen-free or oxygen-limited conditions in the reactors. The metabolic and physiological responses of nitrifiers to anaerobic and anoxic conditions have received considerable attention in recent years. Nitrifier denitrification, in which nitrite is used as alternative electron acceptor instead of oxygen by ammonia-oxidizing microbes, has been extensively described in the literature [55][56]. The potential for endogenous oxygen production by ammonia oxidizers has also been covered in recent research [57][58]. There have even been indications of heterotrophic denitrification in *Nitrosomonas europaea* [59]. However, it is highly unlikely that these mechanisms alone provide sufficient energy for active growth of AOB. They are instead more likely to primarily serve as mechanisms to maintain the cellular electron balance and mitigate the toxicity of metabolic products [55][56][60].

A fourth possibility is the presence of microaerobic environments, in which both aerobic and anoxic zones coexist. Under such conditions, ammonia oxidation and nitrite oxidation could be immediately followed by denitrification. This simultaneous conversion, rather than the phased conversion that is typically observed in an SBR, may have prevented the accumulation of intermediates, making their detection difficult, as any produced nitrite and nitrate would remain well below the detection limit of the ion chromatograph.

### Attachment

Concerning the heterotrophs, *S. montanus* was only able to maintain a stable population in the coculture reactor if active stirring was reduced to a minimum. The reduced shear was achieved by stirring during feeding, spiking and sampling, while the reactor content was only mixed by aeration. Still, the stable concentration of *S. montanus* was only in the order of magnitude of 10^4^ copies/µL. Due to the formation of opaque aggregates, it could not be determined by standard microscopy whether they were still present as a backbone inside the large clusters, though they could sometimes be observed on the outer surface. Nonetheless, in every coculture experiment, *A. communis* was found attached to filamentous structures by monitoring its fluorescent protein, and granule-like clusters of *T. japonica* seemed to get trapped in the networks as well. This observation suggests that the EPS produced by *A. communis* does help with attachment to the filaments, while the PAO clusters mainly support intraspecies aggregation.

While *T. japonica* did not show its intended metabolic traits, it clearly demonstrates the structural importance of PAO bacteria, as witnessed in granular enhanced biological phosphate removal (EBPR) systems. Some single cells with SYTO9-positive, mScarlet-I-negative signals were also adhered to *S. montanus*, but it was not possible to pinpoint the exact species here (without FISH analysis). Overall, by the end of the experiments, large opaque aggregates were formed, though when active mixing was reduced, a lot of loosely attached structures (in a transparent gel-like matrix) were observed as well. When qPCR sampling of the biofilm of Experiment I was performed, all species were present in similar ratios as in the supernatant, even though *A. communis* was expected to be the main constituent of the biofilm (both due to the color and the fact that it produces a lot of extracellular polymers [31]). Therefore, we hypothesize that the m-Scarlet-I fluorescence of the flocs in Figure 8 should not be interpreted as the sole presence of *A. communis* and that also here the presence of all species can be expected (no qPCR analysis was performed). In terms of the settling fraction of the biomass, the increased PAO copy number was expected due to its ‘granular’ and, therefore, dense appearance. The prevalence of *N. europaea* in the supernatant compared to the settled fraction, versus and equal presence of *N. winogradskyi* in supernatant and settled fraction, was, however, not expected. While one could argue that *N. winogradskyi* is therefore better at attaching to the heterotrophs, this is not reflected in the (lower) observed concentrations of this NOB over time. Its concentration is therefore more likely determined by the availability of nitrite, which is in turn dependent on the AOB activity and oxygen availability.

### Coculture dynamics

During inoculation of every coculture reactor, all species had the same target OD. This value led to a drastically different copy number for *S. montanus* depending on whether the applied preculture was shaken or stirred. This issue illustrates the need for a calibration of copy numbers to biomass/OD for the filament in different aggregation states. Interestingly, a large drop in *T. japonica* copy number (of around one decade) was consistently observed in the first 2 days after inoculation. Given that the growth rate of *A. communis* is almost ten times higher than any other organism in the coculture, this drop could be explained by the competition for oxygen during initial growth (since no competition for glucose is possible given that *A. communis* cannot process sugars). Note that in this respect, the motility of *A. communis* is in high contrast with the dense clusters of the PAO, as well. As soon as gas cycling was initiated (while *A. communis* reached its stationary phase), *T. japonica* copy number started to recover and reached similar concentrations as *A. communis*. Metabolically, like in the pure culture studies and regardless of the applied carbon source, no polyphosphate cycling was observed. Nevertheless, despite different trajectories of the individual species, a stable coculture could be obtained. This defined and simplified model consortium is now ready as a tool for bottom-up studies on activated sludge, which can provide the fundamental knowledge needed to solve questions that cannot be completely addressed with top-down studies alone. It allows for investigating the microbial interactions, as well as wastewater treatment performance under different operational conditions in a more mechanistic way, without uncontrolled community shifts.

## Acknowledgements

The authors would like to thank Prof. Kristel Bernaerts for her helpful input during this research and Dries Grauwels for helping with the qPCR procedure. Copilot was used for improving the English spelling and grammar, as well as enhancing the flow of the text.

