## Supplemental File for "Development of a stable five-species activated sludge model consortium as a tool for bottom-up aggregation and interaction studies"

### Supplementary files

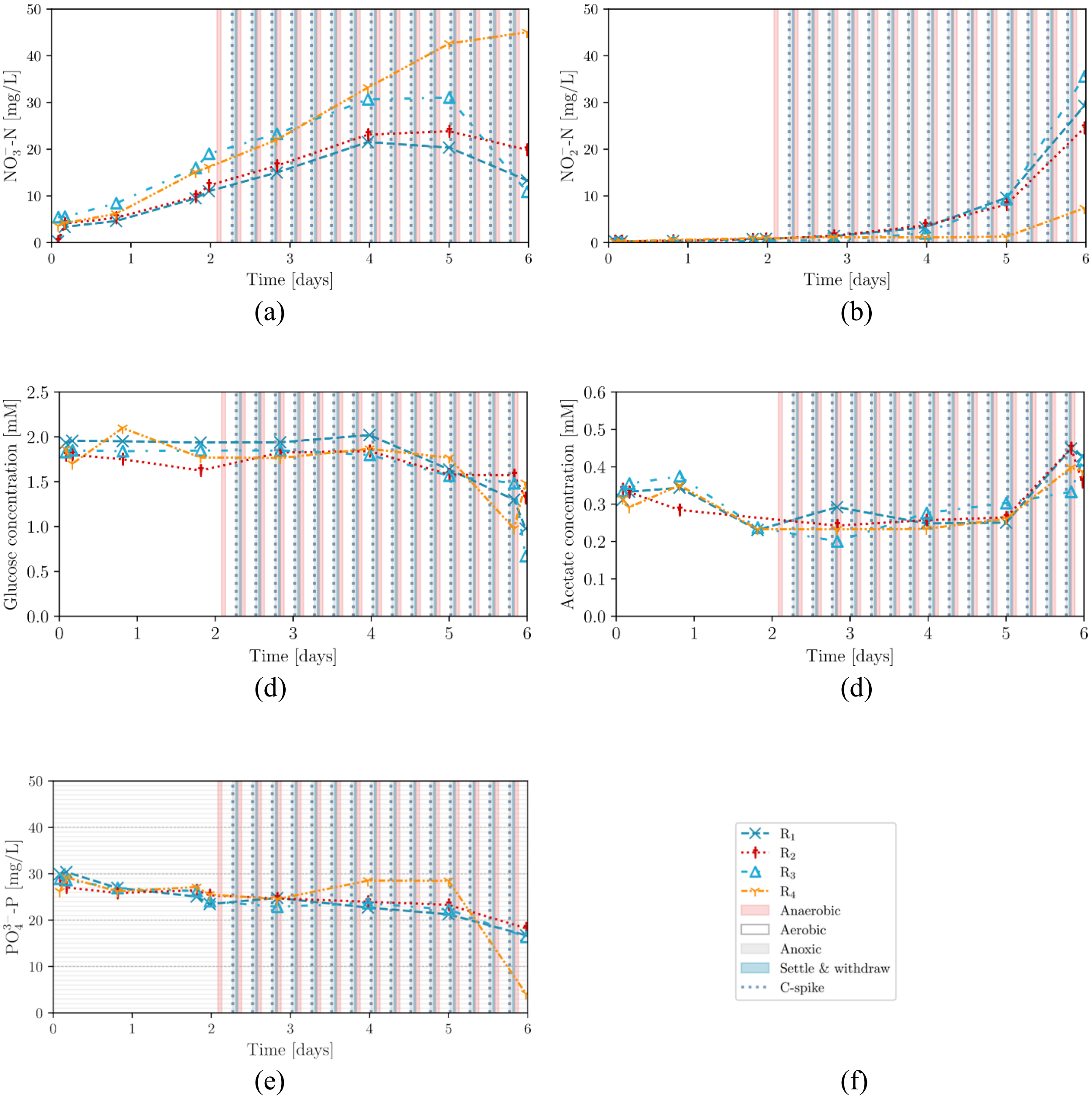



Figure S1: Metabolite concentrations in the four biological replicates of Experiment I during the initial batch phase and the batch phase with gas cycling. Panels show the temporal profiles of (a) $NO_3^-$, (b) $NO_2^-$, (c) glucose, (d) acetate, and (e) $PO_4^{3-}$. Panel (f) presents the legend.

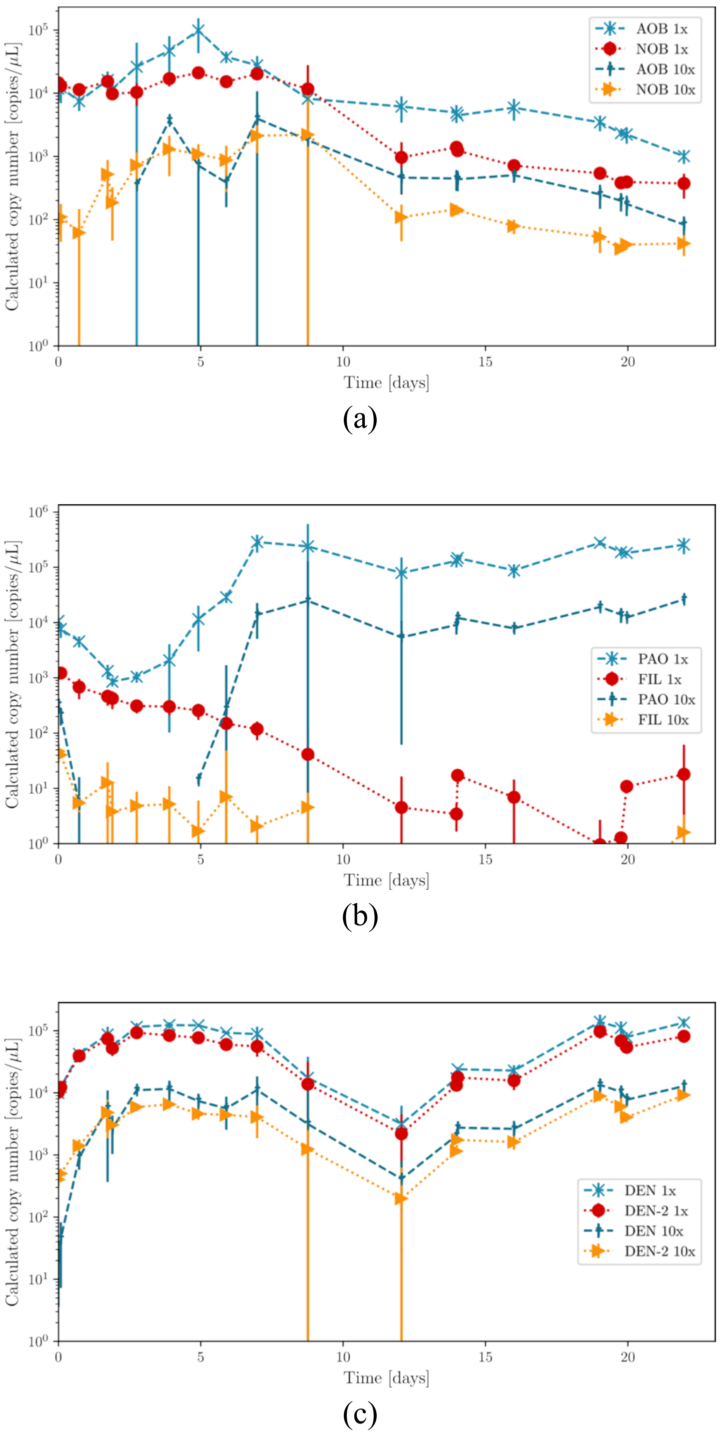


Figure S2: qPCR results from Experiment I showing the original samples and their tenfold dilutions over time. (a) AOB and NOB, (b) PAO and FIL, and (c) duplicate DEN samples. The results obtained from the diluted samples indicate the absence of PCR inhibition, while the agreement between duplicate measurements demonstrates reproducibility.

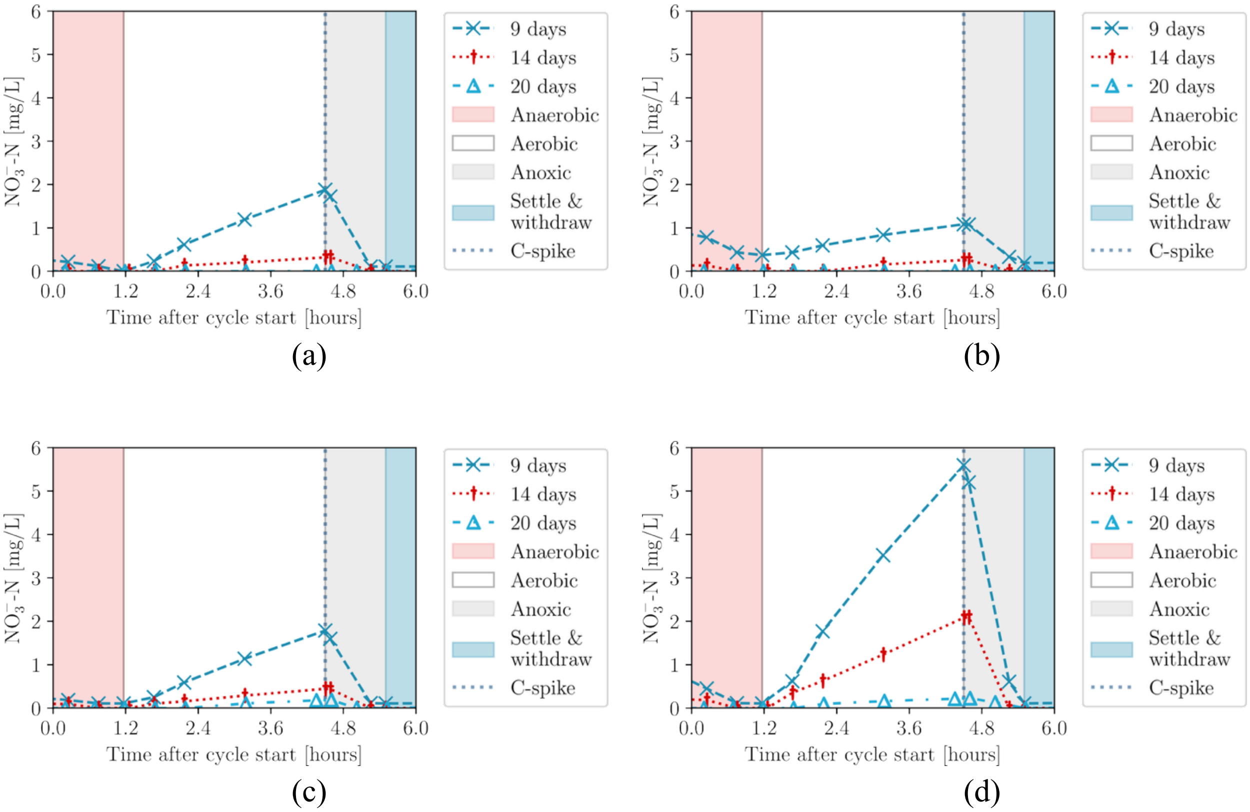


Figure S3: Nitrate concentrations in the four biological replicates throughout selected SBR cycles during Experiment I.

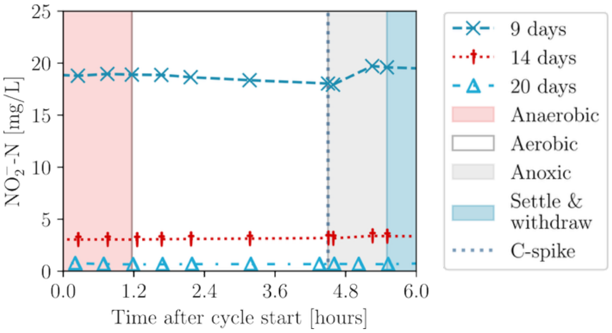


(a)

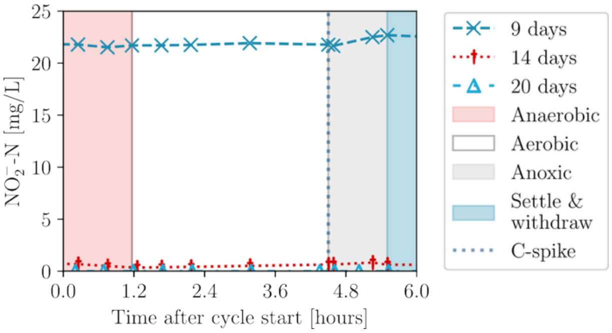


(b)

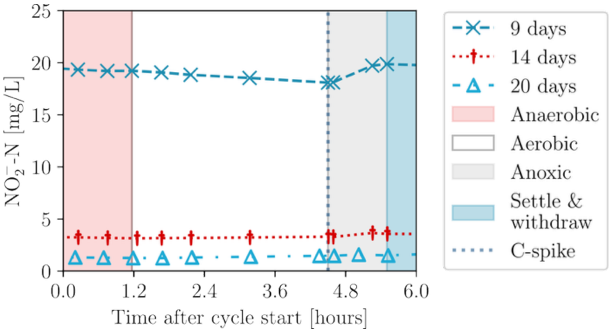


(c)

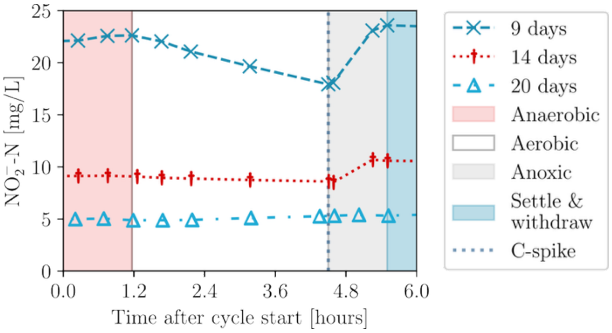


(d)

Figure S4: Nitrite concentrations in the four biological replicates throughout selected SBR cycles during Experiment I.

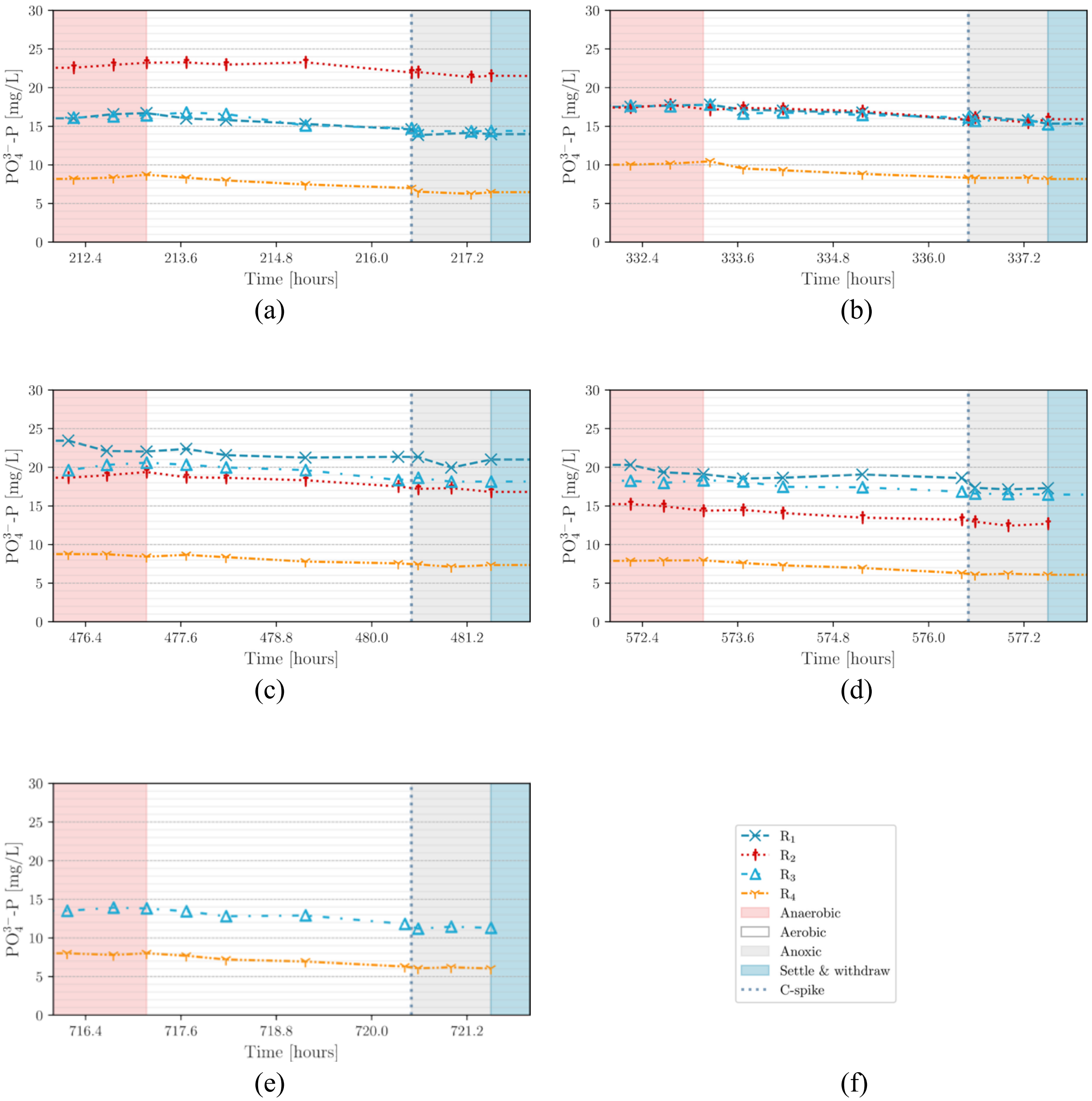


Figure S5: Phosphate concentrations in the four biological replicates during Experiment I, throughout complete SBR cycles after (a) 9 days, (b) 14 days, (c) 20 days, (d) 24 days and (e) 30 days. Panel (f) presents the legend. Panels (d) and (e) show results where nitrate was added to the spiking solution.

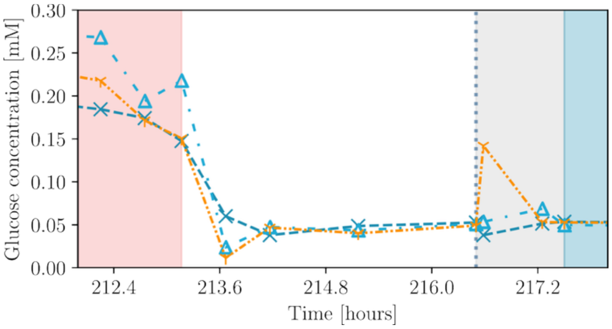


(a)

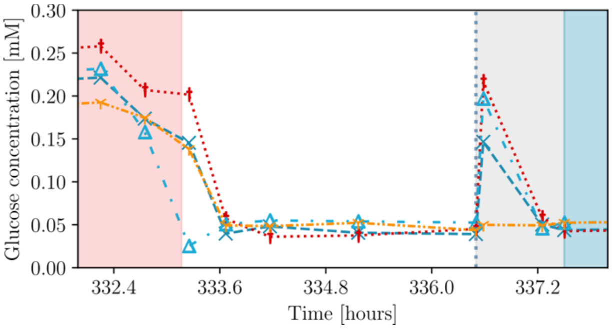


(b)

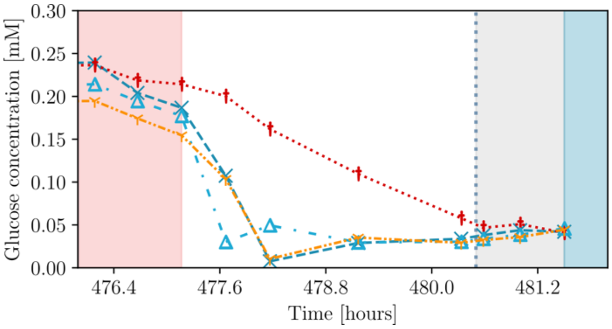


(c)

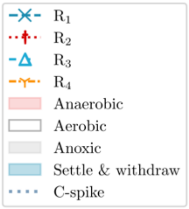


(d)

Figure S6: Glucose concentrations in the four biological replicates during Experiment I, throughout complete SBR cycles after (a) 9 days, (b) 14 days and (c) 20 days. Panel (c) shows results where the carbon source in the spiking solution was switched from glucose to acetate. Panel (d) presents the legend.

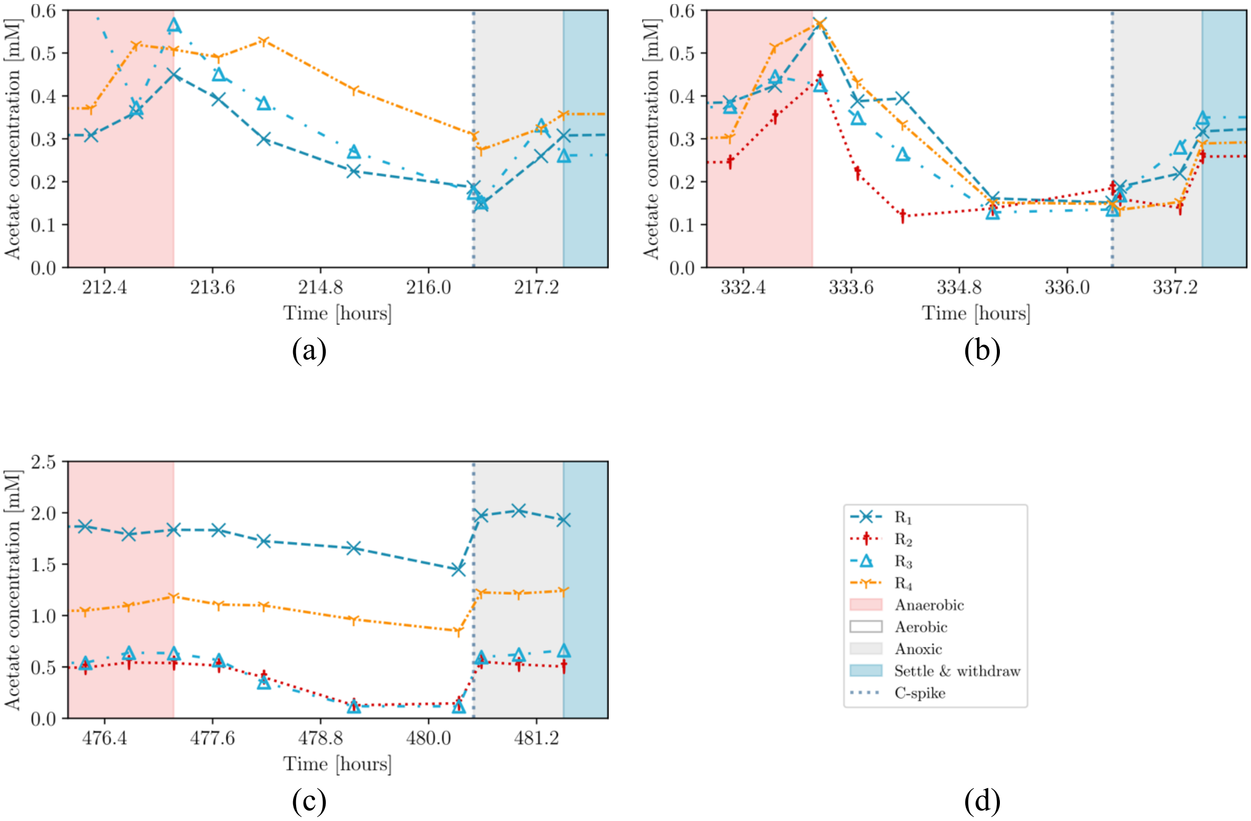


Figure S7: Acetate concentrations in the four biological replicates during Experiment I, throughout complete SBR cycles after (a) 9 days, (b) 14 days and (c) 20 days. Panel (c) shows results where the carbon source in the spiking solution was switched from glucose to acetate. Mind that the y-axis range in Panel (c) goes up to 2.5 mM. Panel (d) presents the legend.

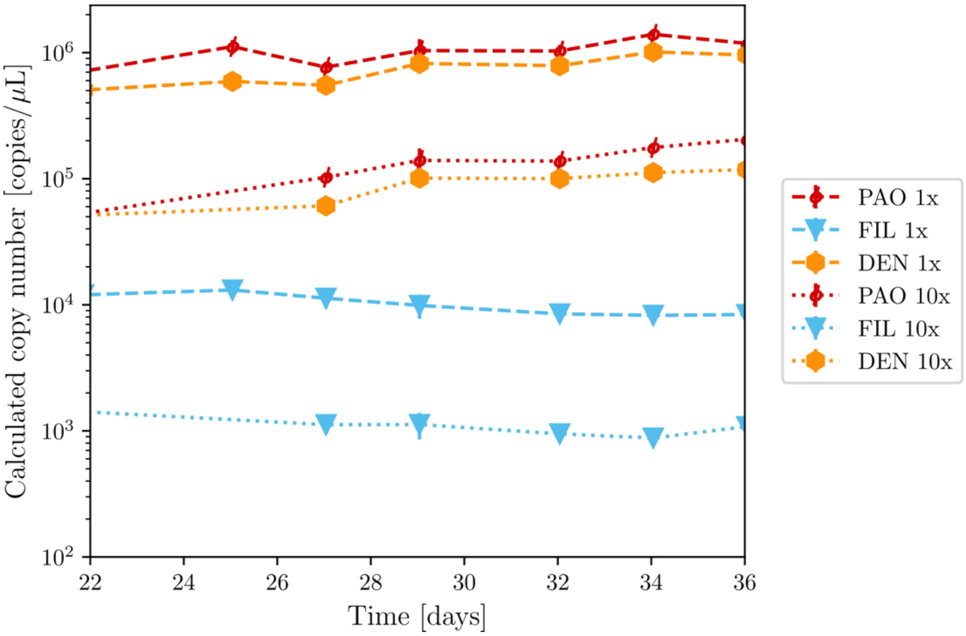


Figure S8: Results of the dilution tests for the qPCR measurements during the stable phase of Experiment II. No inhibition was observed.

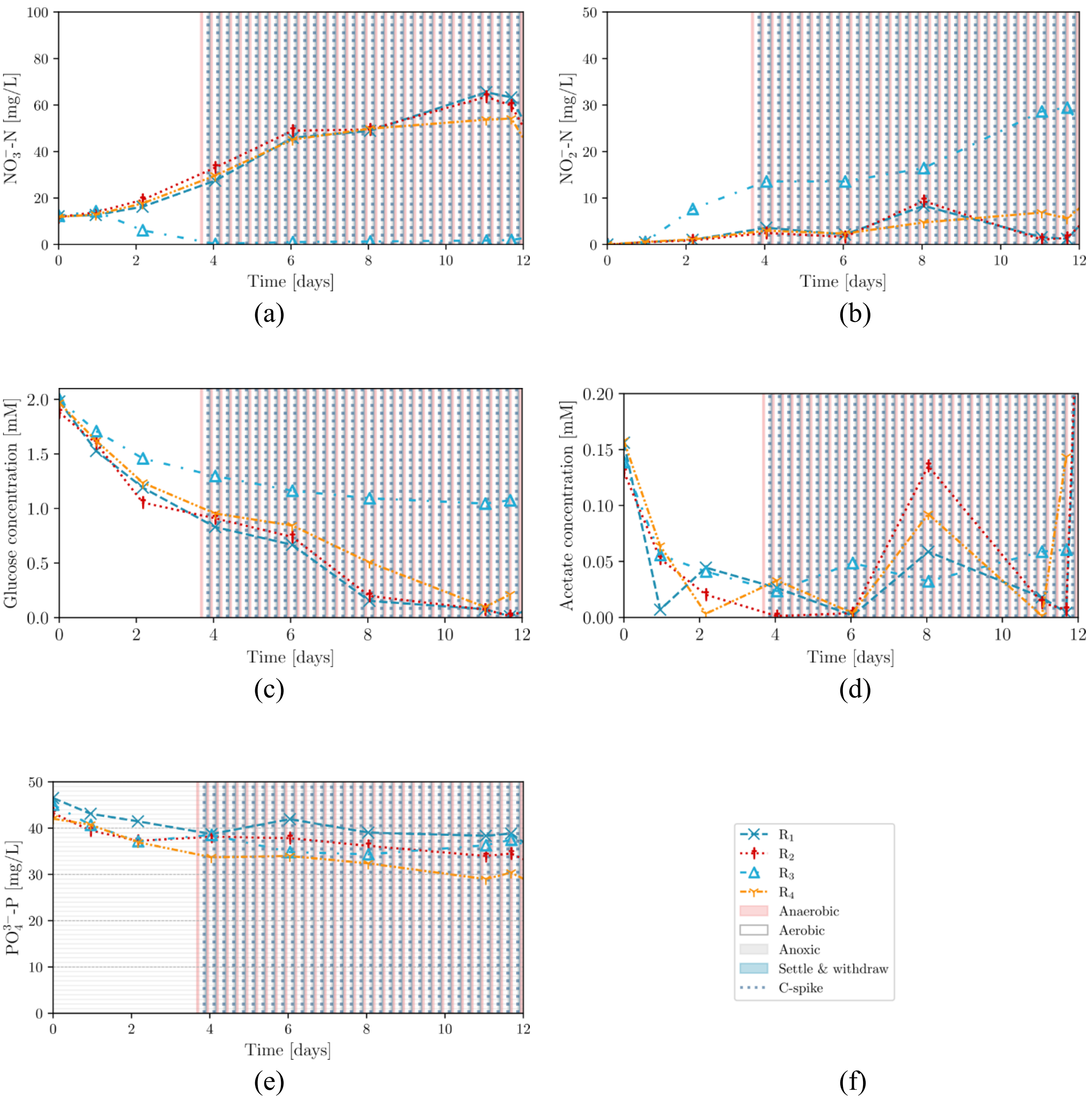


Figure S9: Metabolite concentrations in the four biological replicates of Experiment II, during the initial batch phase and the batch phase with gas cycling. Panels show the temporal profiles of (a) $NO_3^-$, (b) $NO_2^-$, (c) glucose, (d) acetate, and (e) $PO_4^{3-}$. Panel (f) presents the legend. R3 was unintentionally operated under non-aerated conditions until day 12, which explains the observed denitrification.

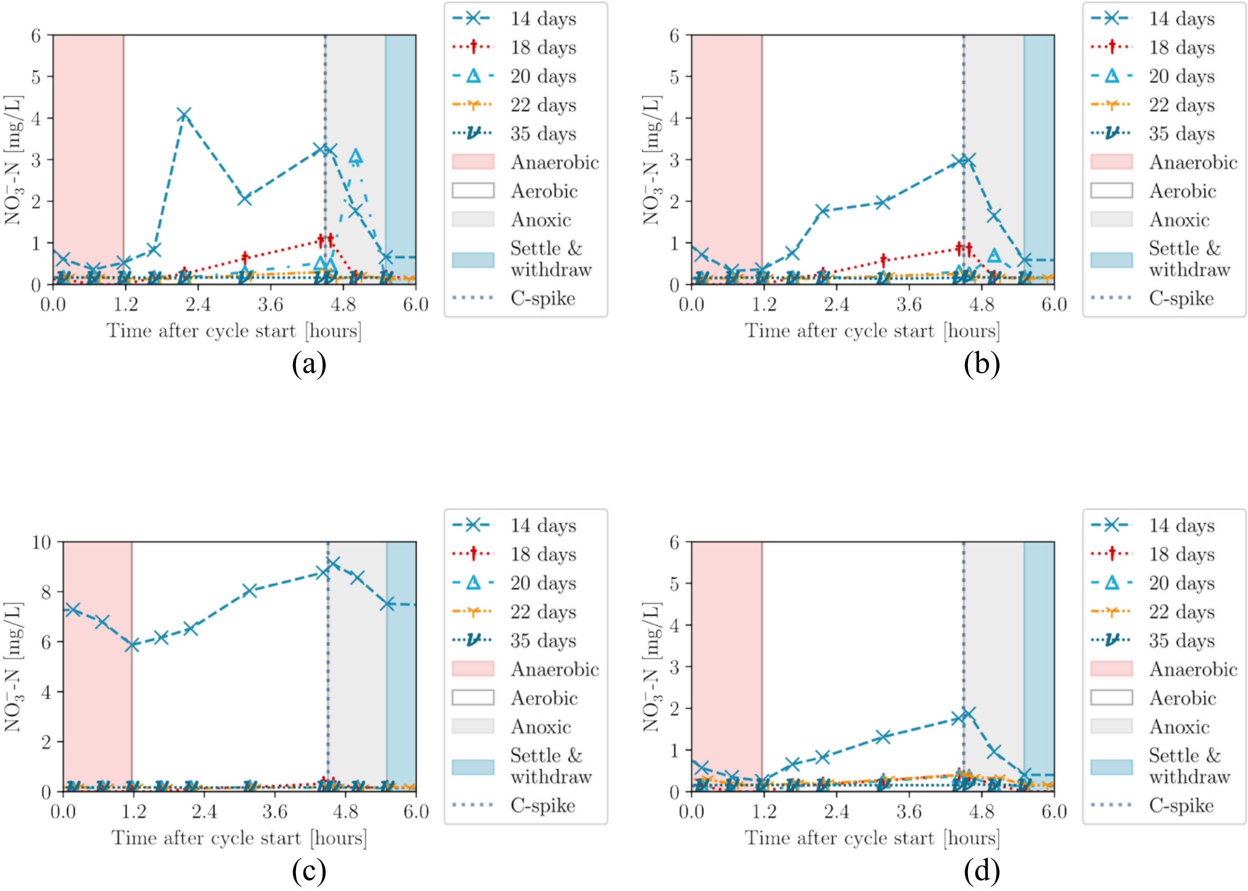


Figure S10: Nitrate concentrations in the four biological replicates throughout selected SBR cycles during Experiment II. R3 (c) was unintentionally operated under anaerobic conditions until day 12.

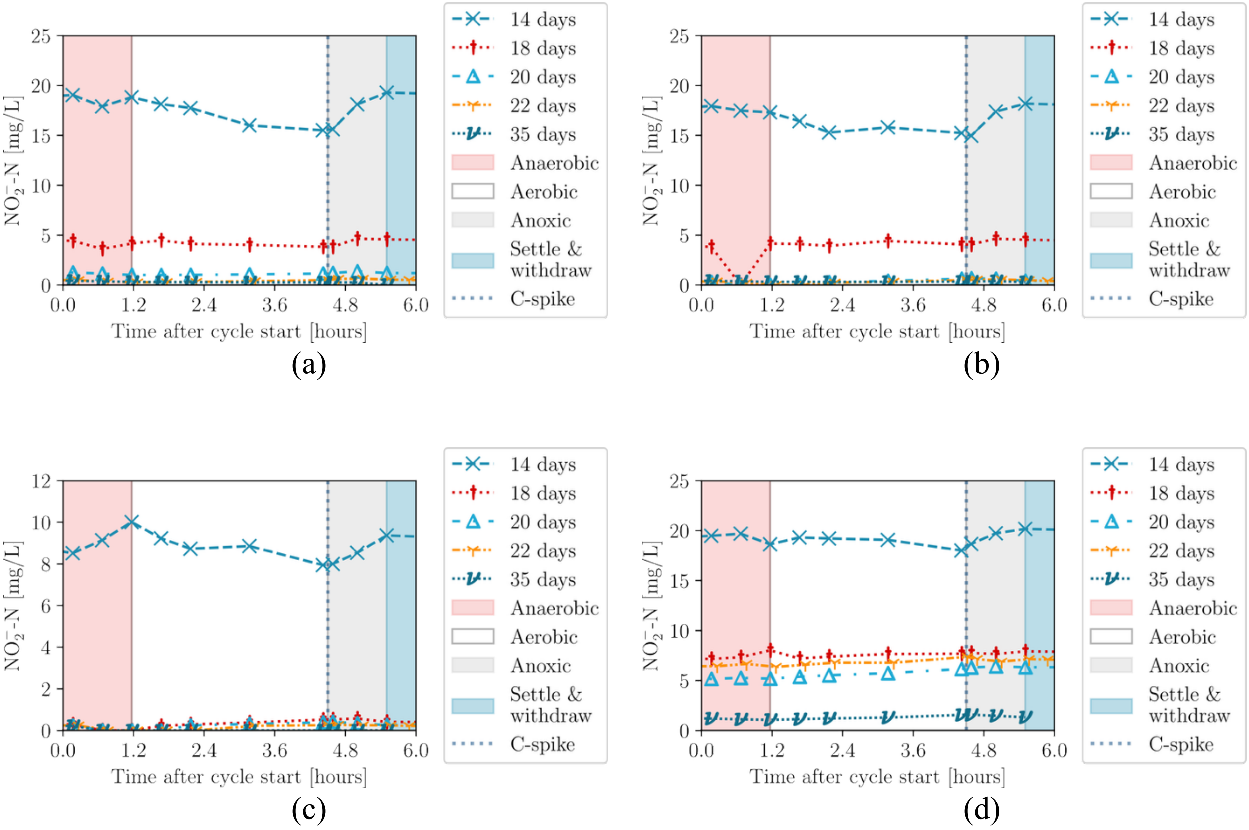


Figure S11: Nitrite concentrations in the four biological replicates throughout selected SBR cycles during Experiment II. R3 (c) was unintentionally operated under anaerobic conditions until day 12.

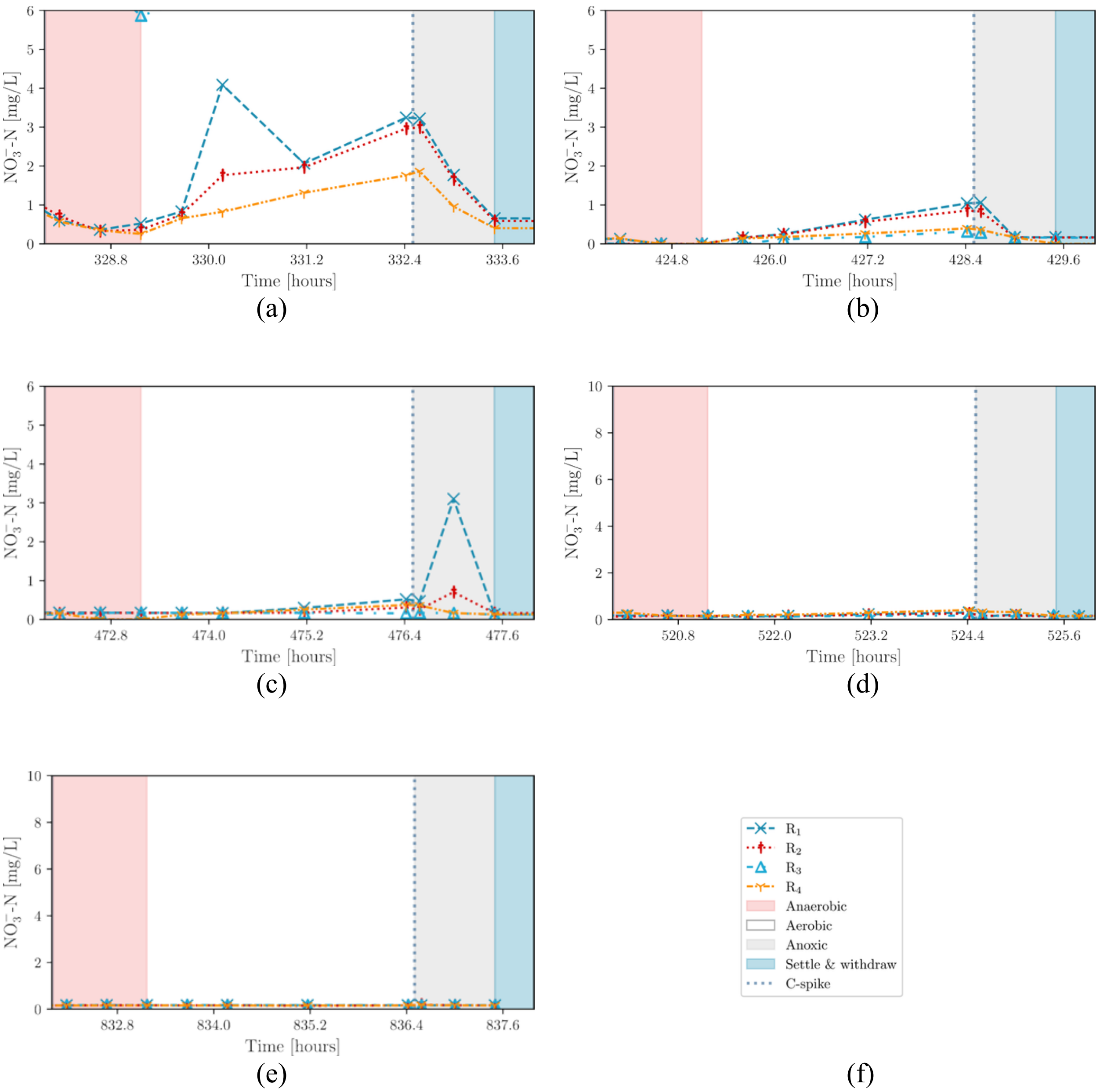


Figure S12: Nitrate concentrations in the four biological replicates during Experiment II, throughout complete SBR cycles after (a) 14 days, (b) 18 days, (c) 20 days, (d) 22 days and (e) 35 days. Panel (f) presents the legend.

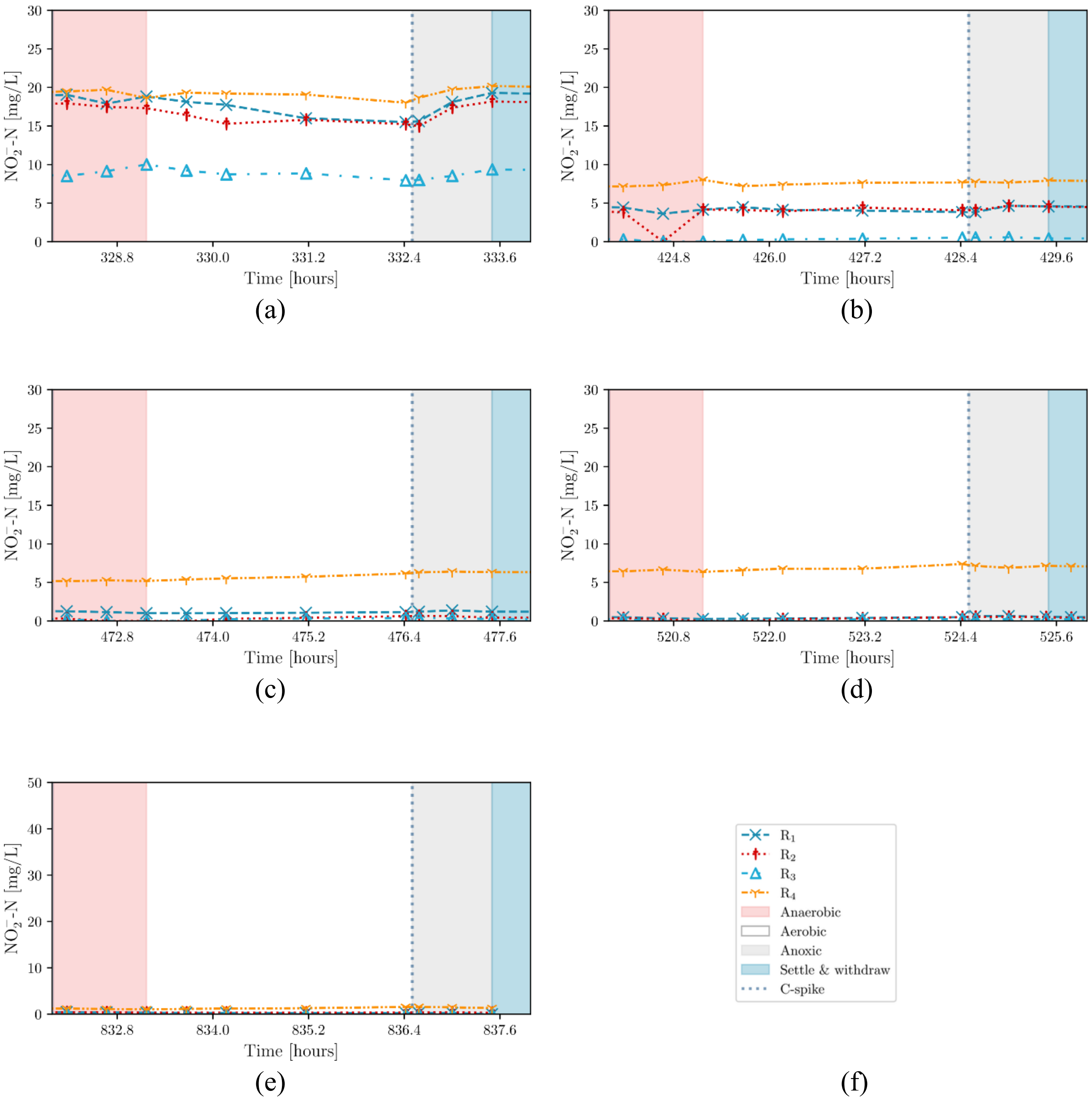


Figure S13: Nitrite concentrations in the four biological replicates during Experiment II, throughout complete SBR cycles after (a) 14 days, (b) 18 days, (c) 20 days, (d) 22 days and (e) 35 days. Panel (f) presents the legend.

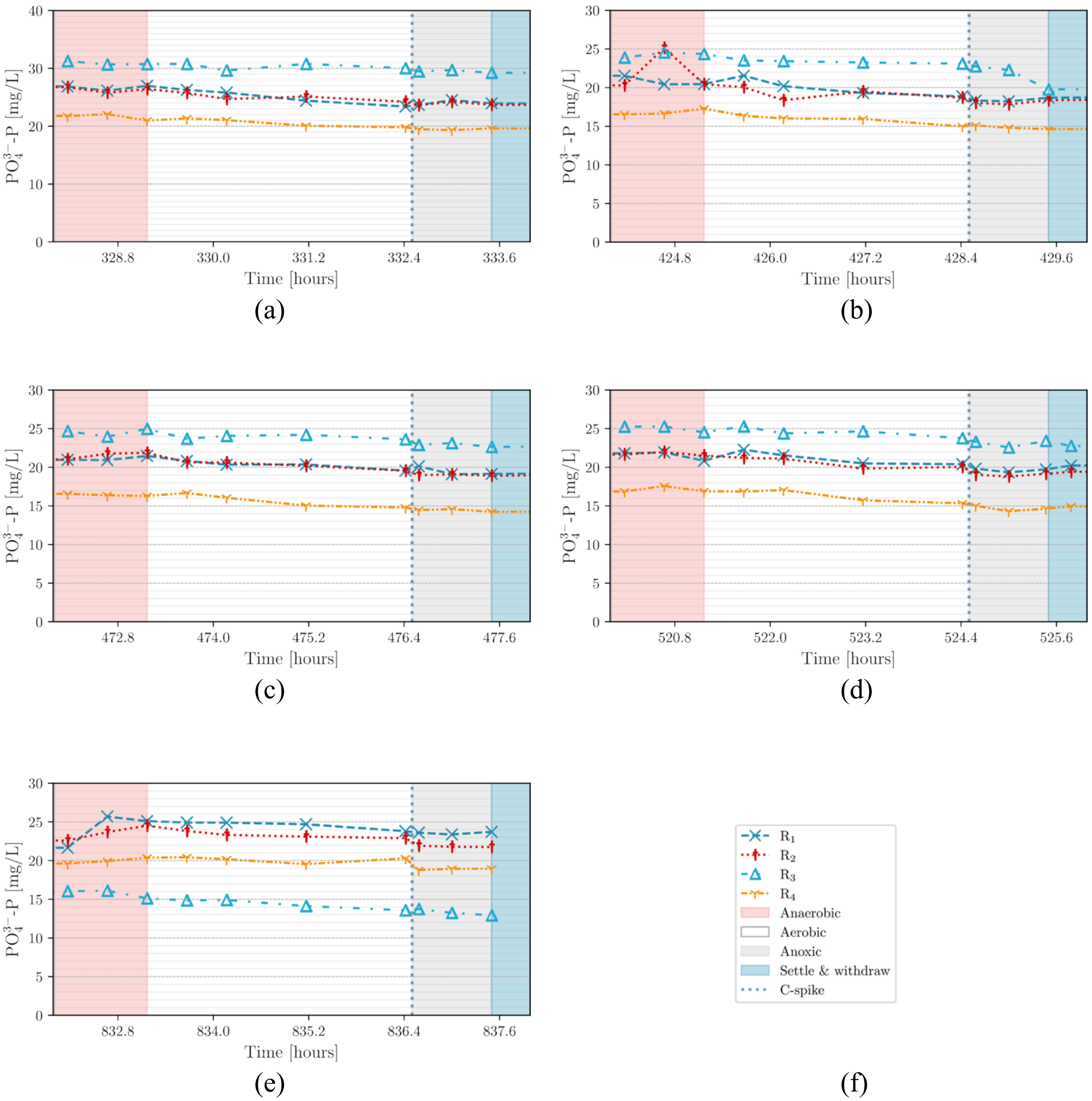


Figure S14: Phosphate concentrations in the four biological replicates during Experiment II, throughout complete SBR cycles after (a) 14 days, (b) 18 days, (c) 20 days, (d) 22 days and (e) 35 days. Panel (f) presents the legend.

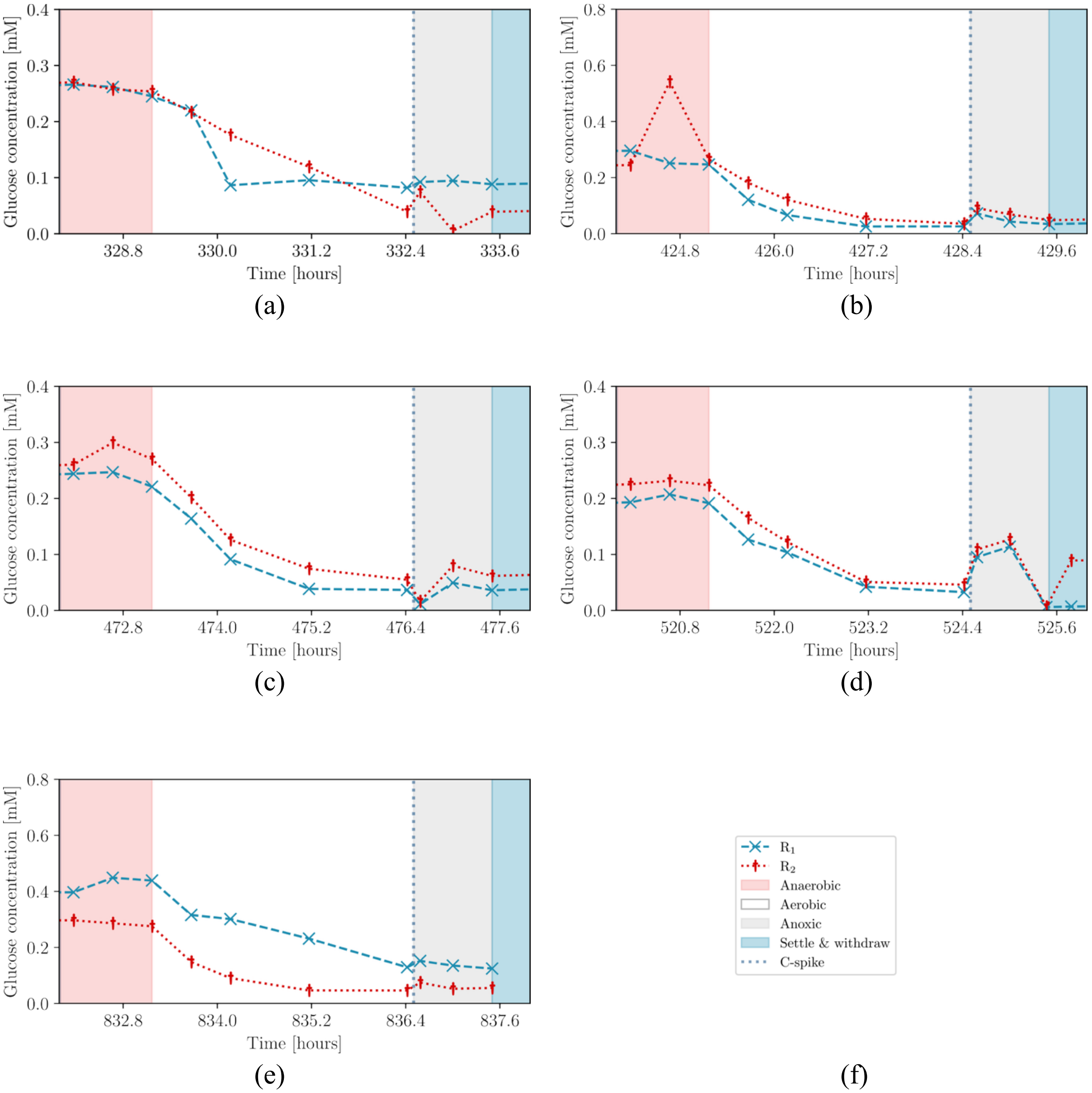



Figure S15: Glucose concentrations in the four biological replicates during Experiment II, throughout complete SBR cycles after (a) 14 days, (b) 18 days, (c) 20 days, (d) 22 days and (e) 35 days. Panel (f) presents the legend.

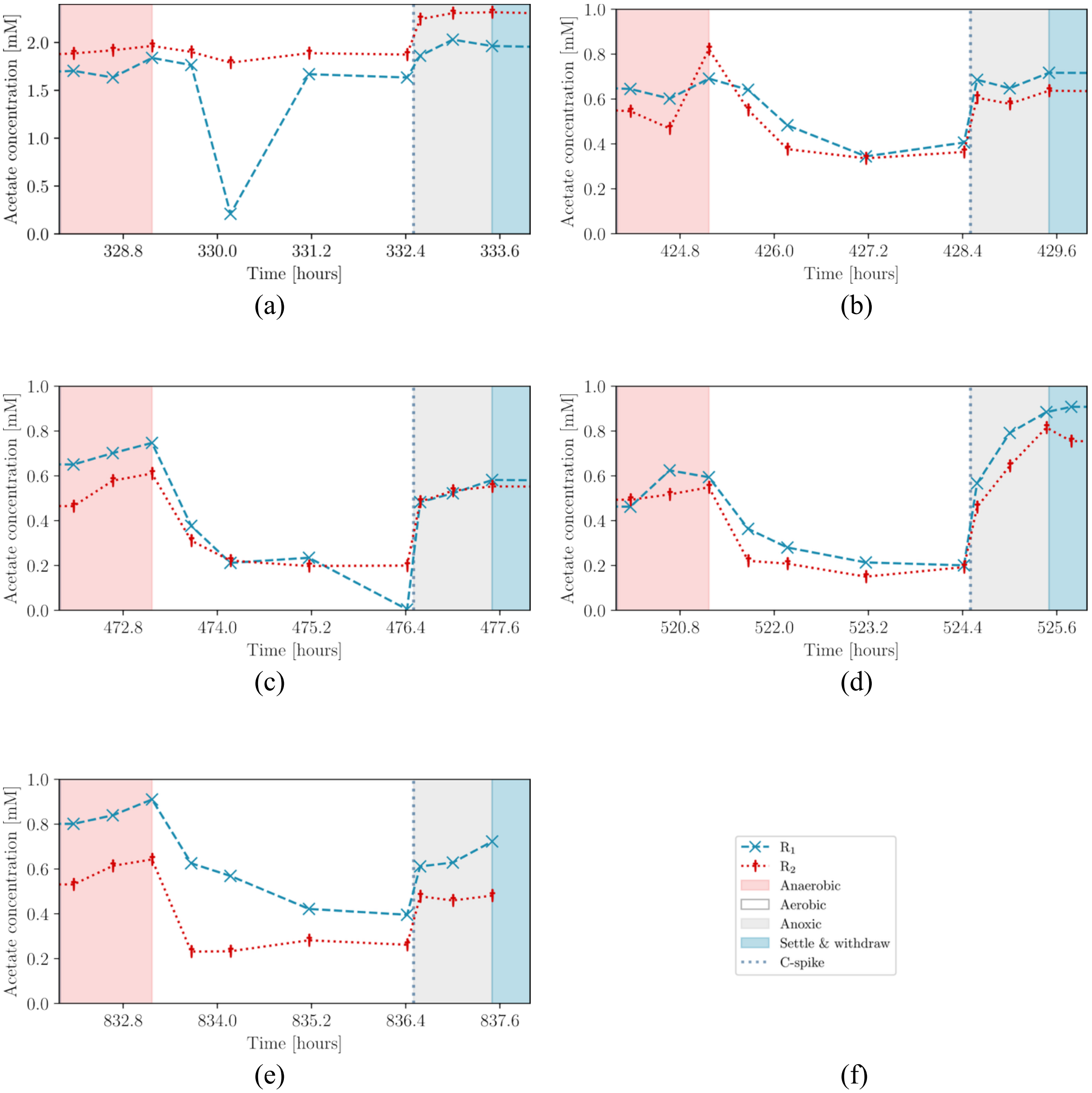



Figure S16: Acetate concentrations in the four biological replicates during Experiment II, throughout complete SBR cycles after (a) 14 days, (b) 18 days, (c) 20 days, (d) 22 days and (e) 35 days. Panel (f) presents the legend.

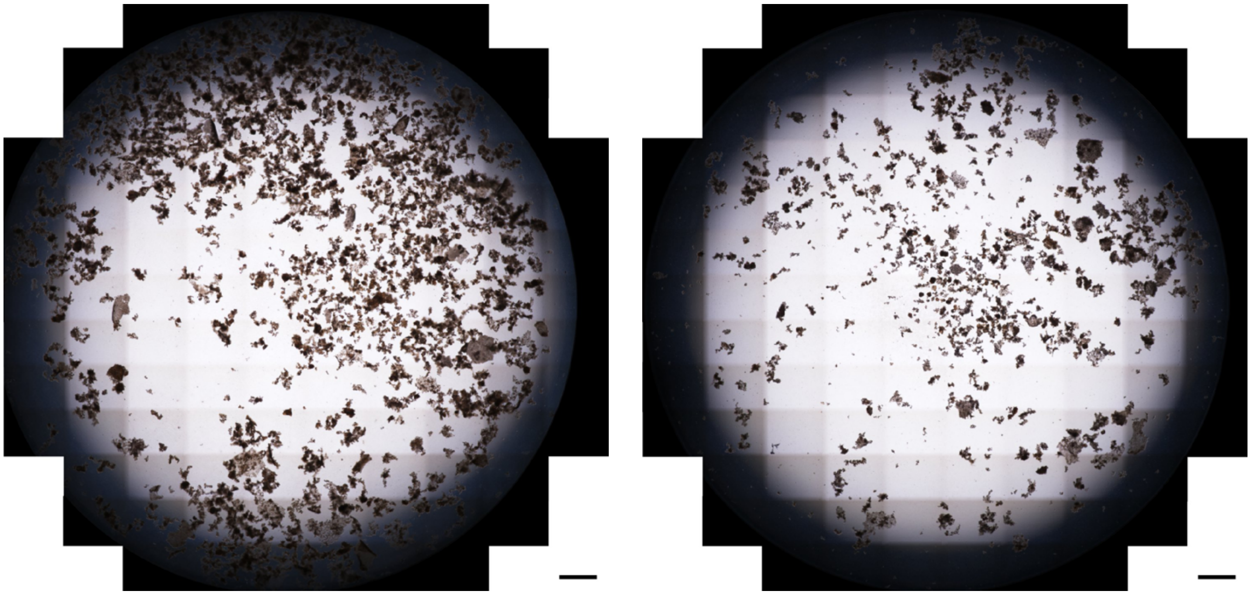

(a) (b)

Figure S17: Overview brightfield images of wells in a 12-well plate containing 1 mL of reactor content from Experiment II on day 22. Scale bars represent 1 mm.

Table S1: Primers and probes for standard template generation by PCR and for qPCR analysis

| | Gene | Oligos | | Source | Amplicon length (bp) |
| --- | --- | --- | --- | --- | --- |
| PCR standard template | *amoA* | (amoA-1F)<br>GGGGTTTCTACTGGTGGT | (amoA-2R)<br>CCCCTCKGSAAAGCCTTCTTC | [61] | 490 |
| | *nxrA-nxrB* | (nxrA-1F)<br>GCATGGATCCGGTGTGGATCA | (nxrB-1R)<br>CCGTGCTGTTGAYCTCGTTGA | [62] | 1595 |
| | *nifH* | (nifH-Az-1F)<br>CAAATCCACCACCACCCAGA | (nifH-Az-1R)<br>CCGACGATGGAGGTGTCTTC | This work (sequence cf. [63]) | 806 |
| | *ppk1* | (ppk1-jap-1F)<br>GCCATCAAGCAGACCCTCTA | (ppk1-jap-1R)<br>GATGTGGCAGTAGCGGATGA | This work (sequence cf. [31]) | 244 |
| | *sthA*<br>*(S. montanus)* | (sthA-mon-1F)<br>CATAGCCCTCGTCACTCCCA | (sthA-mon-1R)<br>GCGATGTGGCCGTTGTA | This work (cf. GenBank KF614510.1) | 250 |
| | *sthA*<br>*(S. natans)* | (sthA-F)<br>CGCTGCTCTATTCCTTCGTC | (sthA-R)<br>GGCGTAACCGTCATAGCTGA | [64] | 143 |
| qPCR | *amoA* | (nerF)<br>GTCCCATGTAATCAGCCATC | (nerR)<br>CACACTACCCCATCAACTTC | [49] | 221 |
| | | 6-FAM (nerTaQ) BHQ-1<br>ATAGAACAGCAGACCGAAGAATCCACCTCCAACCA | | | |
| | *nxrB* | (nxrB-2q-F)<br>CGACTATTTCGAGCCGTGGA | (nxrB-2q-R)<br>CGCCTCAATCGTGTCCATGT | This work (sequence cf. [62]) | 123 |
| | | JOE (nxrB-2q-Taq) BHQ-1<br>AACCTGATCACTGCGCCTCTGGCTGACGA | | | |
| | *nifH* | (nifH-Az-2q-F)<br>TGCAACACGCTGAGATCCG | (nifH-Az-2q-R)<br>ATCGGGGTCGGGATAACGAA | This work (sequence cf. [63]) | 126 |
| | | ROX (nifH-Az-2q-Taq) BHQ-2<br>ACCGTGCCCTGGCTCGCAAGATCGTCGATA | | | |
| | *ppk1* | (ppk1-jap-2q-F)<br>CAAACAGGTTCTCGCCGTC | (ppk1-jap-2q-R)<br>AGCTTGCAGTGGGTCTTCAG | This work (sequence cf. [31]) | 135 |
| | | 6-FAM (ppk1-jap-2q-Taq) BHQ-1<br>AACAACATCTCCTGGGCCCGCAAGCTCGA | | | |
| | *sthA*<br>*(S. montanus)* | (sthA-mon-2q-F)<br>TTCCAGACGATGCAGTACCC | (sthA-mon-2q-R)<br>ACGCCGGGAAAGGTGAA | This work (cf. GenBank KF614510.1) | 122 |
| | | JOE (sthA-mon-2q-Taq) BHQ-1<br>TCAAGCCGCGCAGCTTCATCTACGGCT | | | |
| | *sthA*<br>*(S. natans)* | (sthA-nat-2q-F)<br>CTCTATCGGCACCGCAATCT | (sthA-nat-2q-R)<br>TCAGCGTCAGGTAAGTGATGTA | This work (sequence cf. [65]) | 51 |
| | | JOE (sthA-nat-2q-Taq) BHQ-1<br>TGGTTCCGATGGTCGTGCGCATCGGTT | | | |
